# Cellular Identity and Evolutionary Dynamics of Drosophila Central Brain Asymmetry

**DOI:** 10.64898/2026.12.21.775941

**Authors:** Yifeng Wang, Alisa del Pilar Jiménez García, Johann W. Markovitsch, Nicole Rolke, Guang Hu, Thomas Hummel, Qi Zhou

## Abstract

Brain lateralization is widespread across Bilateria, yet how the left-right (L-R) asymmetry of neural circuits is organized and diversified over evolutionary timescales remains poorly resolved. The central complex (CX) is a deeply conserved, bilaterally-symmetric hub of the insect central brain that regulates various cognitive and motor functions. In *Drosophila melanogaster* (*D. melanogaster*), previous studies identified the asymmetrical body (AB), a lateralized CX circuit neuropil organized by a single class of SA^uni^ afferent neurons. Here, we show that CX lateralization is conserved across *Drosophila* species, but varies in the direction and magnitude of asymmetry. Transgene expression revealed the lateralized SA^uni^ neurons in *Drosophila yakuba* (*D. yakuba*), allowing us to determine the conserved morphological identity of this AB principal cell type via the transcription factors (TFs) Grain and Lim1. In *D. melanogaster*, the synaptic cell adhesion molecule Fasciclin2 (Fas2) in SA^uni^ supports circuit lateralization and feeding behavior, but its expression is absent in SA^uni^ of *D. yakuba*. We identified a single intronic regulatory element necessary and sufficient for *fas2* expression in SA^uni^ neurons with distinct accessibility between both species. Thus, *Drosophila* brain lateralization shares a unique neuron class with a fast-evolving molecular program to diversify circuit asymmetry among species.

**Significance:** Left–right differences in brain organization are common across animals, but how they persist and change over the course of evolution is poorly understood. Our study shows that an asymmetric neural circuit can maintain its overall architecture even as its regulatory landscape and synaptic molecular identity change across *Drosophila* species. This separation between stable circuit architecture and flexible molecular regulation provides a framework for understanding how evolution diversifies lateralized neural circuits without altering their fundamental organization. The evolutionarily variable synaptic molecule Fas2 supports circuit function, thereby illustrating how subtle, flexible components might shape conserved circuits.

## Introduction

Hemispheric specialization was long considered unique to the human brain, but evidence accumulated over the past decades showed that brain lateralization is widespread among animal nervous systems (1–4). Across Bilateria, structural and functional brain asymmetries have been associated with enhanced cognitive performance and complex behaviors. Human individuals with pronounced language asymmetry tend to score higher on verbal IQ tests and reading assessments (5, 6) while pigeons with lateralized visual object recognition locate food more efficiently (7). The underlying left-right (L-R) asymmetry in brain circuit organization shows species-specific features: Despite a similar visual system asymmetry in chicken, different relay neurons display structural asymmetry compared to pigeons (8, 9). Understanding how brain lateralization supports behavioral adaptation requires better insights into the evolutionary dynamics of circuit asymmetry across related species. Comparative studies of the vertebrate habenula showed shared features of L-R asymmetry across multiple subdomains and nuclei, but defining evolutionary trajectories is challenging due to limited knowledge about the cellular architecture (10–13).

The insect central complex (CX) is a highly conserved brain compartment whose organization and function are preserved across insect taxa and share key architectural and functional features with vertebrate midbrain regions (14, 15). The CX of *Drosophila melanogaster* (*D. melanogaster*) contains a bilateral neuropil with genetically-defined structural and molecular differences between the left (L) and right (R) hemispheres (14, 16, 17). This asymmetrical body (AB) supports long-term memory acquisition and modulates feeding behavior (17–20). While most AB neurons target the AB bilaterally, a unique class of SA^uni^ neurons provides synaptic input exclusively into the AB-R (Fig. 1A and B) (16). Developmental analysis demonstrated that SA^uni^ neurons initially extend bilateral projections to both AB-R and AB-L and subsequent unilateral axon retraction from the L hemisphere results in the lateralized neuron morphology (19–21). Following axon remodeling, SA^uni^ neurons organize the interhemispheric asymmetry of the AB neuropil by recruiting more post-synaptic partners to the AB-R than to the AB-L, thereby generating overall CX circuit lateralization. The synaptic adhesion molecule Fasciclin2 (Fas2), which is expressed by SA^uni^ neurons beginning in early pupal development, further supports circuit lateralization at the level of synaptic growth (20).

**Figure 1:**
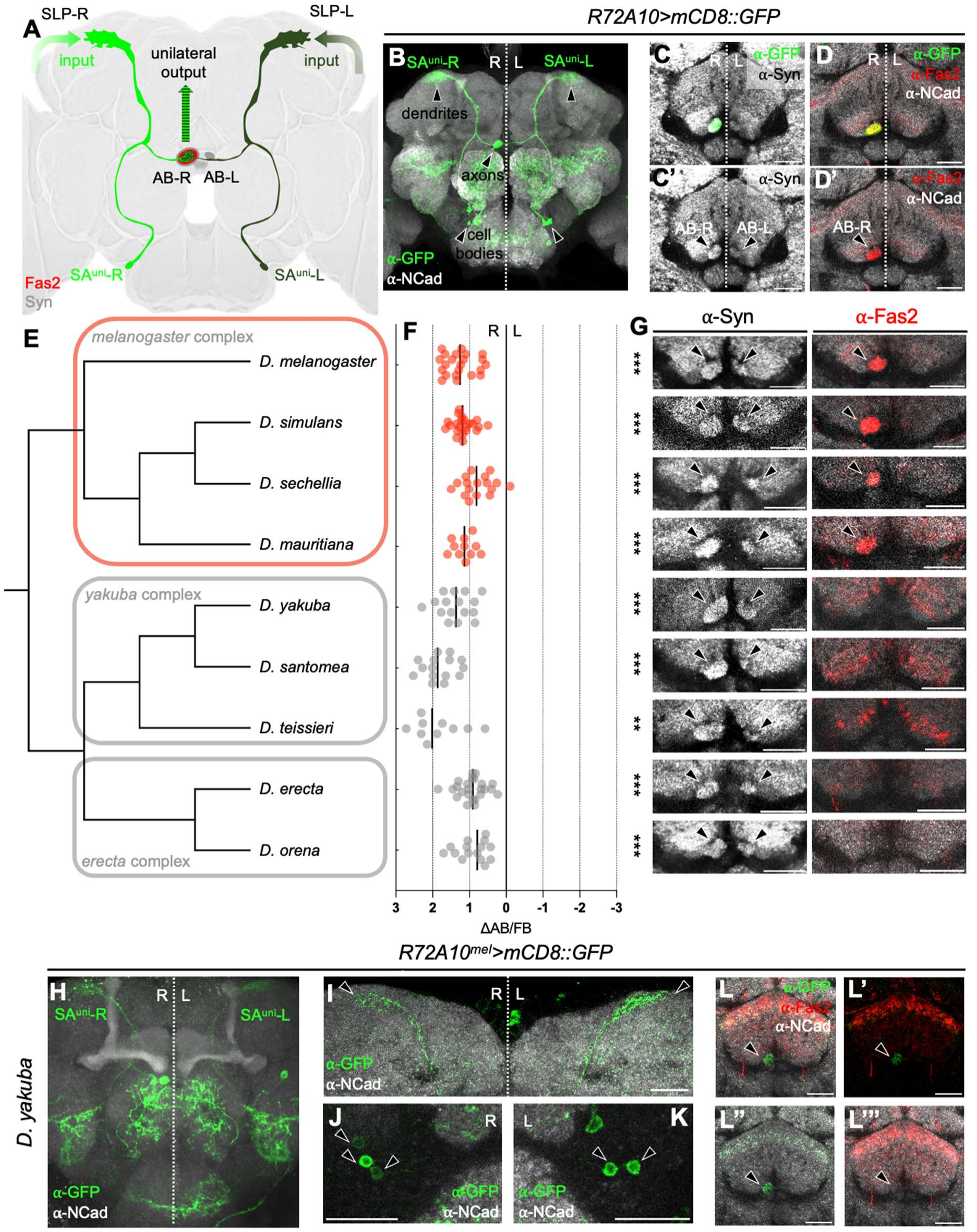
R-directed AB lateralization is a shared feature among species of the *melanogaster* subgroup. A Schematic illustration of left-right (L-R) asymmetry of SA^uni^ neurons in the central brain of *Drosophila melanogaster*. A group of 8-10 neurons in each hemisphere (SA^uni^-L, SA^uni^-R) relay bilateral input in the SLP (L/R) exclusively to the right asymmetrical body (AB-R) neuropil of the central complex (CX). The bilateral AB neuropil (AB-R/-L) can be visualized by Synapsin (Syn) expression (dark grey), while the presynaptic localization of Fasciclin 2 (Fas2) expression in SA^uni^ revealed their unilateral connectivity (red). B SA^uni^ neurons can be labeled by *R72A10-GAL4* driven GFP expression. Overall neuronal morphology including cell body position, dendrites and axon convergence at AB-R (arrowheads). C-D Colabeling with Synapsin (anti-Syn, grey) and Fasciclin2 (Fas2, red) to visualize bilateral AB asymmetry and unilateral SA^uni^ connectivity, respectively. E-G Syn and Fas2 immunostaining of the AB neuropil in closely related species of *D. melanogaster* (*melanogaster* subgroup), which are phylogenetically subdivided into three complexes (*melanogaster*, *yakuba* and *erecta* in E). In all 9 *Drosophila* species, AB-R is consistently larger than AB-L (*P < 0.05, **P < 0.01, ***P< 0.001, n ≥ 10, two-sided paired Wilcoxon signed-rank test, detailed statistics in SI Appendix, Dataset S1A), while Fas2 localization to AB-R is specific to *melanogaster* complex species (n ≥ 10). The level of L/R asymmetry (asymmetry index, ΔAB/FB) varies between species and among individuals of the same species. H A transgenic line of *D. yakuba* carrying the SA^uni^ reporter *R72A10mel-GAL4* labels a cluster of SLP-AB projection neurons that recapitulate the morphological features of *D. melanogster* SA^uni^ neurons. Dendrites (arrowheads in I) are bilaterally positioned in the SLP region, while cell bodies (arrowheads in J and K) are bilaterally localized at the anterior ventral brain. L These Fas2-negative neurons exhibit unilateral AB-R innervation. Anti-Ncadherin (a-NCad) was used as a neuropil marker. Arrowheads in C, G and L indicate AB neuropils. The phylogenetic tree was adapted from (28). Scale bars: 20 µm.

So far the AB neuropil has been described for *D. melanogaster* and Muscoid flies (22) but seems absent in other insect clades indicating an evolutionary novelty within the Diptera lineage (14, 23–25).

Here, we adopt a comparative approach to determine the morphological and molecular dynamics of AB lateralization across 25 *Drosophila* species spanning 40 million years of evolution (26). We found that AB asymmetry is a common trait across *Drosophila*, with high species-specific differences in the degree of L-R asymmetry but rare changes in the direction of lateralization. We determined the molecular identity of SA^uni^ neurons by comparative Hi-C and ATAC-seq analysis between *D. melanogaster* and *D. yakuba*. Shared morphological identity, defined by a conserved set of transcription factors (TFs), contrasts with high divergence in neuronal differentiation of SA^uni^ neurons. Differences in the expression of synaptic adhesion molecule Fas2 in SA^uni^ neurons of *D. melanogaster* and *D. yakuba* can be traced back to a cis-regulatory element with species-specific chromatin accessibility. Thus, a conserved cellular architecture of *Drosophila* central brain asymmetry is diversified by molecular programs for brain circuit organization

### A conserved CX asymmetry with a divergent synaptic signature among close relatives of *D. melanogaster*

In *D. melanogaster* the AB neuropil exhibits a R-directed size asymmetry, at the level of whole neuropil marked by Synapsin (Syn)-positive presynaptic sites (Fig. 1C). In addition, the unilateral localization of synaptic Fas2 expressed by SA^uni^ neurons (19, 20), provides a cell-type specific marker for interhemispheric asymmetry (Fig. 1D). To determine if CX lateralization of *D. melanogaster* is shared by closely-related species of the *melanogaster* subgroup we compared the Syn and Fas2 expression across nine species subdivided into 3 phylogenetic complexes (Fig. 1E). To account for species-specific body and brain sizes, neuropil size differences between AB-L and AB-R were quantified using an asymmetry index, i.e. the normalized area of anti-Syn staining for AB and the Fan-Shaped Body (FB) (ΔAB/FB, Material and Methods) (Fig. 1F and G). For all *melanogaster* subgroup species, we found a consistent R-directed AB lateralization (Fig. 1E-G and SI Appendix, Dataset S1A; AB-R > AB-L, *P* < 0.01, two-sided paired Wilcoxon signed-rank test). The average ΔAB/FB varied significantly among species complexes, with the *yakuba* complex showing higher asymmetry levels than both the *melanogaster* and *erecta* complexes (Kruskal–Wallis test followed by Dunn’s multiple-comparison test, adjusted P < 0.001 for both comparisons). Within the melanogaster complex, *D. melanogaster* had the highest average ΔAB/FB value (1.26), although this increase was significant only relative to *D. sechellia* (Dunn’s test, adjusted P = 0.00182). In addition, the ΔAB/FB also varies within populations, with *D. teissieri* showing the greatest range (min. ≈0.58; max. ≈2.72). This variation in AB size asymmetry among individuals aligns with previous findings in *D. melanogaster* (16). Interestingly, in contrast to the conserved asymmetrical morphology, a unilateral Fas2 protein expression in the AB-R was detected only in *melanogaster* complex species but not within *yakuba* and *erecta* complexes (Fig. 1G). Strong anti-Fas2 staining can be detected in other central brain areas of all nine species (e.g. mushroom body (MB) and ellipsoid body (EB) (SI Appendix, Fig. S1), the absence of Fas2 signal at the AB neuropil is not attributable to anti-Fas2 epitope divergence. Therefore, R-directional lateralization of the AB represents a shared feature of *Drosophila* central brain organization, but species differ in the level of asymmetry and synaptic Fas2 expression, a marker for SA^uni^ neurons in *D. melanogaster*.

As AB asymmetry in *D. melanogaster* is induced by the Fas2-positive SA^uni^ neurons, we were wondering about the conservation of this neuron type between species with either Fas2-negative or Fas2-positive AB-R. Therefore, we generated transgenic GAL4 lines of *D. simulans* and *D. yakuba*, introducing the SA^uni^-specific enhancer sequence *R72A10* from *D. melanogaster* (*R72A10^mel^* (27)). Similar to *D. melanogaster*, *R72A10^mel^-GAL4* labelled a bilateral cluster of Fas2-positive SA^uni^ neurons with cell bodies at the anterior ventral brain and dendrites localized to the SLP region in *D. simulans* (SI Appendix, Fig. S2). The same type of SA^uni^ neurons is labeled by *R72A10^mel^* transgenic lines of *D. yakuba* despite the absence of Fas2 expression. (Fig. 1H-L). These results suggest that the AB principal neuron type underlying circuit lateralization in *D. melanogaster* is conserved in *D. yakuba* and *D. simulans*, but with a distinct synaptic protein signature in the former and a shared signature in the latter.

### Conserved SA^uni^ neurons show rapid divergence of cis- and trans-regulatory programs

Given the distinct synaptic protein signatures of conserved SA^uni^ neurons, we wondered about the extent to which these cell types differ between *D. melanogaster* and *D. yakuba* in their 5 million years of divergence. To establish a regulatory framework for *D. melanogaster* SA^uni^ neurons, we generated RNA-seq and transposase-accessible chromatin (ATAC-seq) profiles from FACS-isolated SA^uni^ neurons labelled by the neuron-specific split-GAL4 combination *R52H03-AD* ∩ *R72A10-DBD* (16, 27, 29) (Fig. 2A and SI Appendix, Fig. S3). Because SA^uni^ neurons are too scarce (∼18 cells per adult brain) (30) for direct chromatin interaction profiling, we further generated Hi-C maps from *R72A10-GAL4*-labelled SA^uni^-enriched neuronal populations and integrated these datasets to link candidate cis-regulatory elements (CREs) to their putative target genes (Fig. 2A, Methods).

**Figure 2:**
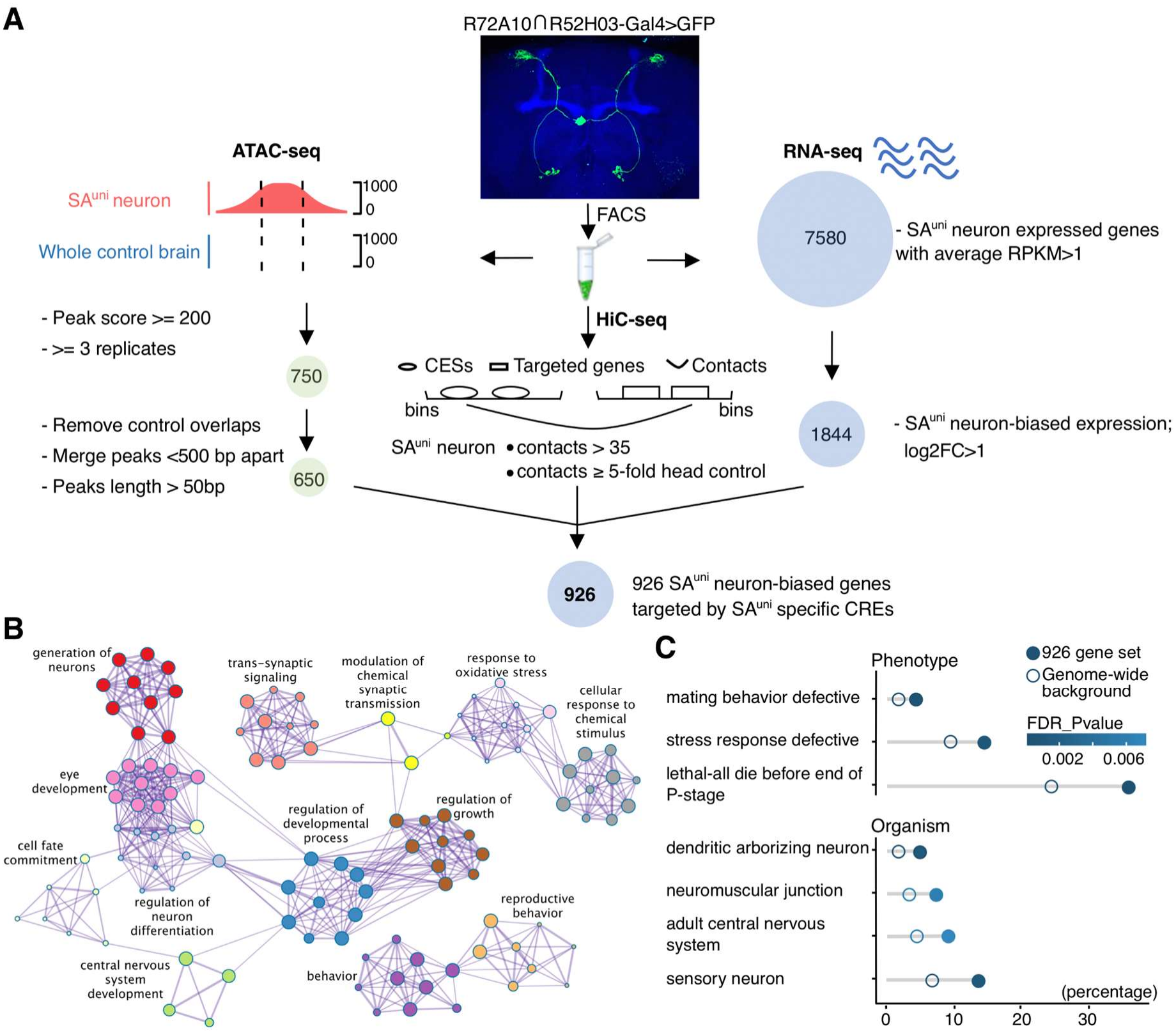
SA^uni^ neuron-specific regulatory framework integrates transcription, chromatin accessibility, and chromatin contacts in *D. melanogaster*. A RNA-seq and ATAC-seq were performed on FACS-isolated SA^uni^ neurons labeled by a split-GAL4 driver (*R52H03-AD* ∩ *R72A10-DBD*), and Hi-C was generated from an SA^uni^-enriched neuronal population labeled by *R72A10-GAL4* to obtain sufficient material (see Methods). Integration of these datasets identified SA^uni^-biased genes regulated by SA^uni^ neuron-specific candidate CREs. B Gene Ontology analysis of the 926 genes linked to SA^uni^-specific candidate CREs. C Phenotype enrichment analysis of the same 926 gene set using ModPhEA (33). Observed values represent the proportion of genes in the analyzed set (solid circle), and expected values represent the genome-wide background (hollow circle).

This analysis identified 7,580 expressed genes, including 1,844 SA^uni^ neuron-biased genes, and 650 SA^uni^-specific CREs (Fig. 2A and SI Appendix, Figs S4-S6 and Dataset S1 B-C). The SA^uni^-specific CRE set recovered the known SA^uni^ targeting elements *R72A10* and *R52H03*, supporting the cell-type specificity of the accessibility dataset (29) (SI Appendix, Fig. S7). By integrating the chromatin contact information (Methods), we linked 926 SA^uni^-biased genes to at least one SA^uni^-specific CRE through SA^uni^-enriched contacts (Fig. 2A and SI Appendix, Dataset S1D). These 926 linked genes were enriched (*P* < 0.05, hypergeometric test) for Gene Ontology terms related to neuronal differentiation and function (*P* < 0.05, hypergeometric test; Fig. 2B). They were also linked to mutant phenotypes of dendritic morphology, sensory neuron function and mating behavior among others (*P* < 0.05, Fisher’s Exact Test; Fig. 2C and SI Appendix, Dataset S1E). Notably, this regulatory framework included genes with known or inferred roles in lateralized neuronal development and remodeling, such as *Abdominal-B* (*Abd-B*), a regulator of L–R organ asymmetry (31), and the ecdysone-responsive genes *reaper* (*rpr*) and *chitinase 7* (*cht7*), which have been implicated in asymmetric SA^uni^ development (21, 32).

We next applied a comparable profiling strategy to *D. yakuba* SA^uni^ neurons labelled by *R72A10^mel^-GAL4* (SI Appendix, Fig. S8). Using the whole brain as a reference, we identified 1,343 genes enriched in the *D. yakuba* SA^uni^ neurons and 830 SA^uni^ neuron-specific CREs (SI Appendix, Fig. S8 and Dataset S2A and B). Comparison of SA^uni^-biased genes encoding TFs (42 and 33 in *D. melanogaster* and *D. yakuba*, respectively) revealed a shared set of 11 genes (Fig. 3A and SI Appendix, Dataset S2C). To examine whether this TF divergence was associated with accelerated protein-coding evolution, we compared non-synonymous to synonymous substitutions ratios (dN/dS) among shared and species-biased SA^uni^ TF groups but did not detect significant elevation in any group relative to other genes (Kruskal–Wallis test, *P* = 0.8; SI Appendix, Fig. S9). Thus, the species-specific TF signatures observed in SA^uni^ neurons are more consistent with turnovers in TF expression or regulatory deployment rather than with broad acceleration of TF protein evolution.

**Figure 3:**
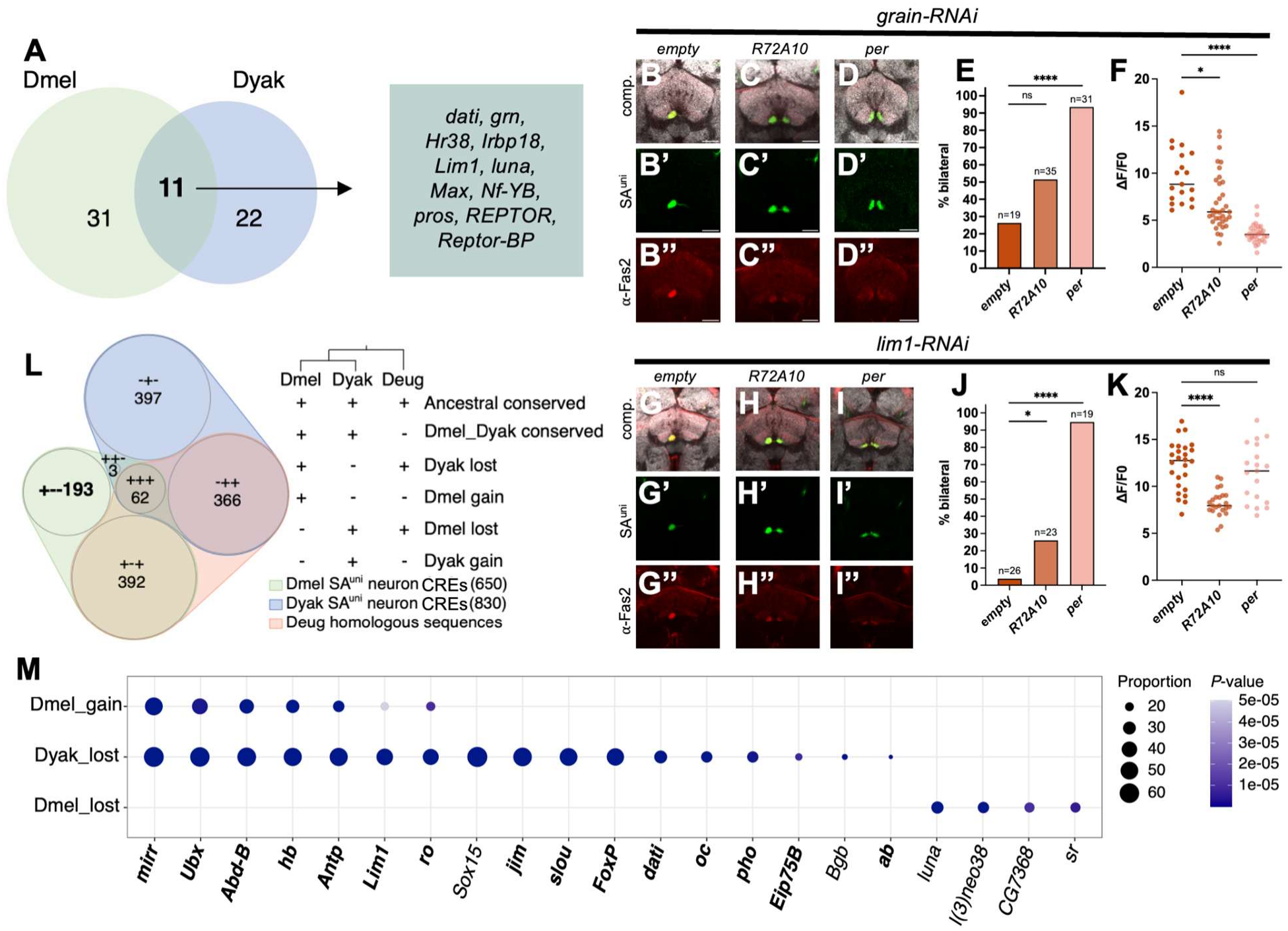
Regulatory elements and TFs features of SA^uni^ neurons across *Drosophila* species. A TF-coding gene with biased expression in SA^uni^ neurons from *D. melanogaster* and *D. yakuba* indicates an evolutionary conserved core identity network of 11 TFs. B RNAi-mediated knockdown of *grain* (B-F) and *Lim1* (G-K) in *D. melanogaster* using two SA^uni^-specific *GAL4* driver lines resulted in a shift from unilateral to bilateral AB innervation, (E, J, chi-square test followed by pairwise Fisher’s exact tests with Bonferroni correction). In addition, Fas2 immunofluorescence in SA^uni^ neurons was significantly reduced following knockdown of *grain* or *Lim1* (F, K, Kruskal–Wallis test with Dunn’s multiple comparisons, data is presented as dot plots with median indicated, \**P* < 0.05, \*\*\*\**P* < 0.0001). L Comparative analysis of conservation and turnover among SA^uni^ neuron-specific CREs identified in *D. melanogaster* and *D. yakuba*, using *D. eugracilis* homologous sequences as an outgroup reference. “+” and “–” indicate the presence or absence of alignable homologous sequences at corresponding loci, respectively. M Motif enrichment across the divergent SA^uni^ neuron-specific CRE categories defined in l. Dot size indicates the proportion of CREs in each category containing the indicated motif, and dot color denotes the motif-enrichment *P*-value. Motifs corresponding to 15 TFs biased in *D. melanogaster* SA^uni^ neurons are highlighted in bold.

To test the function of shared TFs in SA^uni^ (Fig. 3A) we performed RNAi-mediated knockdown of the Grain and Lim Homeobox 1 (Lim1), which are known to regulate distinct aspects of neuronal development (34–39), using the *R72A10-GAL4* line in *D. melanogaster*. Intriguingly, downregulation of either TF resulted in a switch from uni- to bilateral SA^uni^ connectivity (Fig. 3C, D, H and I, SI Appendix, Dataset S3A), indicating their critical roles in controlling the lateralized morphology. To distinguish whether *grain* and *Lim1* function in early (neuronal specification) versus later stages (neuronal differentiation), we repeated the RNAi knockdown experiments using *per-GAL4,* with expression in SA^uni^ precursors (19). This led to a significant increase in the ‘bilateral connectivity’ phenotype in SA^uni^ neurons (Fisher’s exact test, *P* < 0.0001, Fig. 3C, D, H and I, SI Appendix, Dataset S3A), suggesting a critical role in specifying the morphological identity of SA^uni^. To determine the effect of *grain* and *Lim1* downregulation on SA^uni^ synaptic signature, we quantified Fas2 immunofluorescence intensity (ΔF/F0) within the AB-R compartment (Fig. 3F and K, SI Appendix, Dataset S3 B and C). For both driver lines, *R72A10-GAL4* and *per-GAL4*, Fas2 expression in SA^uni^ neurons was significantly reduced (\**P* < 0.05, \*\*\*\**P* < 0.0001, Kruskal–Wallis test). Together, these findings show that Grain and Lim1 are required not only for establishing conserved L-R SA^uni^ neuron connectivity, but also maintain the synaptic Fas2 expression characteristic for *D. melanogaster*.

Although *grain* and *Lim1* function supports synaptic Fas2 in *D. melanogaster*, the shared expression of these trans-regulators does not explain the lack of Fas2 expression in *D. yakuba*. We therefore examined whether divergence of SA^uni^ cis-regulatory landscapes could account for the species-specific difference. We identified 650 SA^uni^ neuron-specific CREs in *D. melanogaster* and 830 in *D. yakuba*, using *D. eugracilis* as a representative close phylogenetic outgroup that retains Fas2 signal in the AB (Fig. 5A) and likely diverged from the *melanogaster* subgroup approximately 30–40 million years ago (40). Genome-wide comparison of SA^uni^ neuron-specific CREs revealed extensive turnover between species: only 65 CREs were shared between *D. melanogaster* and *D. yakuba*, whereas most CREs were classified as species-specific gains or losses (Fig. 3L and SI Appendix, Dataset S3D). We next asked whether these species-specific CRE classes differed in their predicted TF-binding motif repertoire. Motif-enrichment analysis showed that significantly enriched motifs were concentrated mainly in the *D. yakuba*-lost and *D. melanogaster*-gains CRE categories, rather than in the small conserved CRE set (AME (41), *P* < 0.0001, Fisher’s exact test, SI Appendix, Fig. S10). Among these enriched motifs, 15 could be assigned to TFs whose transcriptions were biased toward *D. melanogaster* SA^uni^ neurons, and 7 of these TF-associated motifs were shared between the *D. yakuba*-lost and *D. melanogaster*-gains CRE categories (Fig. 3M). Notably, these included a predicted *Lim1*-binding motif, linking one of the functionally implicated SA^uni^ TFs to the evolutionarily diverged CRE repertoire (Fig. 3M). Together, these results indicate extensive turnover of the accessible SA^uni^ cis-regulatory landscape between *D. melanogaster* and *D. yakuba*, with species-specific CREs carrying predicted TF-binding motifs for TFs expressed in the *D. melanogaster* SA^uni^ neuronal context.

### Synaptic Fas2 expression in SA^uni^ neurons is controlled by a single intronic regulatory element with species-specific chromatin accessibility

The divergent expression pattern of *Fas2* within the homologous SA^uni^ neurons between species (Fig. 1G) is likely attributed to divergence of cis-regulatory elements. In adult *D. melanogaster* and *D. yakuba* brains, Fas2 is strongly expressed in several neuronal populations, most prominently in Kenyon cells of the MB and Ring neurons of the ellipsoid body (EB), a pattern that is common across species of the *melanogaster* subgroup (SI Appendix, Fig. S1). To determine whether *Fas2* expression in SA^uni^ neurons is governed by the same cis-regulatory landscape as other Fas2-positive brain regions, we integrated previously identified SA^uni^-enriched and whole-brain ATAC-seq peaks with strong Hi-C contacts linked to the gene locus. This analysis identified 9 SA^uni^-specific *Fas2* regulatory elements and 14 regulatory elements associated with *Fas2* expression in the remainder of the brain (mainly MB and EB regions), with no overlap between the two sets (Fig. 4A and SI Appendix, Figs S11-S12 and Dataset S4A, Methods). The REDfly database (http://redfly.ccr.buffalo.edu/) catalogues 23 cis-regulatory modules (CRMs) in proximity to the *Fas2* promoter region. Notably, one of our predicted SA^uni^ enhancer candidates (*Fas2_SAuni_EN4*) overlaps with the previously annotated CRM *R11F10* and is situated within the first intronic region of the Fas2 gene locus. In addition, we found four candidate MB and EB enhancers that coincide with annotated CRMs (*R10F07*, *R10D07*, *R11F03*, and *R11B05*) (SI Appendix, Fig. S13 and Dataset S4A).

**Figure 4:**
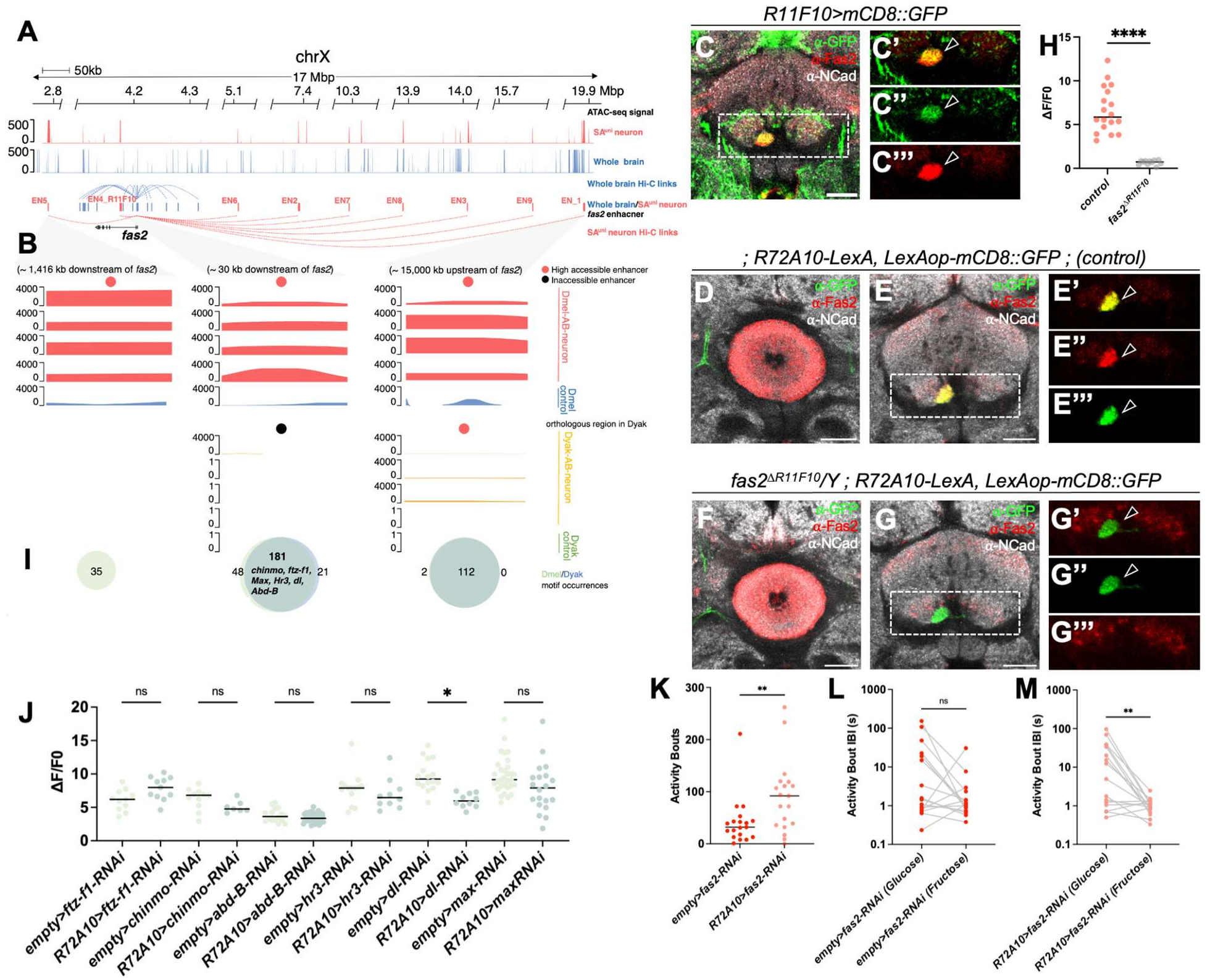
*Fas2* expression in SA^uni^ neurons of *D. melanogaster* depends on the intronic *R11F10* enhancer. A An overview of ATAC-seq peaks across the *Fas2* locus on chromosome X are shown for SA^uni^ neurons (red) and whole brain (blue). The blocks below indicate nine Fas2 enhancers in SA^uni^ neurons (red) and 14 enhancers in the whole brain (blue). Fas2-associated regulatory elements were assigned by integrating ATAC accessibility with *fas2*-linked Hi-C contacts. B Three representative SA^uni^ neuron *Fas2* enhancers in *D. melanogaster*. ATAC-seq signals for these three regulatory elements in *D. melanogaster* and their orthologous sequences in *D. yakuba* are shown as colored peaks. Enhancer accessibility status is indicated by solid dots, with red denoting highly accessible elements and black denoting inaccessible elements. C A previously characterized intronic region of the *Fas2* gene, *R11F10*, drives *UAS-mCD8::GFP* reporter expression in the AB-R, where it colocalizes with Fas2 antibody staining. D-E In flies with an intact *R11F10* element, SA^uni^ neurons (green) colocalize with Fas2 antibody staining (yellow signal in merged images, panels E and E′.). F-G Deletion mutants lacking *R11F10* (*fas2ΔR11F10*) show a loss of Fas2 protein in the AB-R, while Fas2 expression in other neuropils, such as the EB, remains unaffected (see panel F and G’’’). H Quantification of Fas2 immunofluorescence in the AB-R (ΔF/F0) reveals a significant reduction in signal intensity in mutants (*P* < 0.0001, control n= 18, *fas2ΔR11F10* n= 11, two-tailed Mann– Whitney U test). Data are presented as a dot plot with the median indicated. I Venn diagram illustrates the number of shared motifs between *D. melanogaster* SA^uni^ neurons within candidate *Fas2* enhancers and their orthologous sequences in *D. yakuba.* J TF candidate knockdown screen for regulation of *Fas2* expression in *D. melanogaster* SA^uni^ neurons. Six candidate TFs were knocked down using the SA^uni^ neuron-specific *R72A10-GAL4* driver, and Fas2 immunofluorescence intensity was quantified in the AB-R compartment (ΔF/F0). Only knockdown of dl significantly reduced Fas2 fluorescence signal (*P* < 0.05, *empty>dl-RNAi*, n = 16, *R72A10>dl-RNAi* n = 10, Kruskal–Wallis test). K-M *fas2-RNAi* in SA^uni^ neurons increased feeding event frequency (K; *P* = 0.0496, n = 18 per group, Mann–Whitney U test, U = 241). Control flies showed no (L; *P* = 0.28, n = 16, Wilcoxon test, W = 103), whereas *fas2-RNAi* flies had reduced IBIs specifically during fructose feeding (M; *P* = 0.02 n = 16, W = 123,). These results indicate impaired termination of fructose feeding upon Fas2 reduction.

We next tested whether the *R11F10* CRM is indeed active in SA^uni^ neurons by using *R11F10-GAL4* (20, 27) to express *UAS-mCD8::GFP* reporter expression in adult fly brains (Fig. 4C). We found that *R11F10-GAL4* drives GFP expression in SA^uni^ neurons with robust signals in the AB-R compartment (Fig. 4C’’), which overlaps with the expression pattern of Fas2 protein (Fig. 4C’). To further investigate whether *R11F10* is required for the Fas2 expression in SA^uni^ neurons, we used CRISPR/Cas9 genome editing to generate *D. melanogaster* deletion mutants lacking the full 3,893bp intronic element (*fas2^ΔR11F10^* Fig. 4F-G’’’). In flies carrying the intact *R11F10* region (Fig. 4D-E’’’), Fas2 immunostaining in the adult CX can be detected in the EB (Fig. 4D) and AB-R (4E’’’) neuropils. In *fas2^ΔR11F10^* mutant flies Fas2 immunofluorescence was absent from the AB-R compartment (Fig. 4H and SI Appendix, Dataset S4B) but detectable in the EB and MB (Fig. 4F-G’’’). Together, these findings demonstrate that the intronic enhancer region *R11F10* is necessary and sufficient to control SA^uni^-specific *Fas2* expression.

Interestingly, comparative ATAC-seq analysis showed that the *R11F10* intronic region is accessible in *D. melanogaster* SA^uni^ neurons but lacks detectable accessibility in the corresponding *D. yakuba* region (Fig. 4B and SI Appendix, Fig. S13C). In fly species, TFs like *Grh*, *Zelda*, *Twist*, and *Trl* are reported to have ‘‘pioneer activity’’, to remodel closed chromatin and create an open environment for additional activator binding (42, 43), while most of them are usually associated with early fly development such as embryo, or with cultured cells line (44–47). 5 of 9 *D. melanogaster* SA^uni^ neuron *fas2* enhancers contain at least one *Trl* motif, and all 9 enhancers’ flanking regions (2 kb upstream and downstream) have at least one *Trl* motif (SI Appendix, Fig. S11 and S14). In addition to candidate pioneer factors, we compared predicted transcription factor-binding motifs within the *R11F10* region between *D. melanogaster* and *D. yakuba* to identify additional factors that might contribute to species-specific *R11F10* activity. We then integrated motif enrichment with SA^uni^ expression profiles to prioritize candidate pioneer and cell type-specific regulators potentially associated with enhancer accessibility or activity (Fig. 4 I and J and SI Appendix, Figs S14-S16, and Dataset S4 C-E). RNAi-mediated knockdown of candidate TFs (Fig. 4I) in SA^uni^ neurons has only a minor effect on Fas2 expression suggesting a separate mechanism of higher-order chromatin regulation.

As Fas2 expression in SA^uni^ neurons regulates synaptic growth but not asymmetric development (20), and varies across *Drosophila* species, we hypothesized that it may contribute to AB circuit function. Previous studies in *D. melanogaster* have implicated the AB in the regulation of sugar preference under starvation, in which activity of SA^uni^ neurons regulates neuropeptide release of their postsynaptic partners (48, 49). As loss of unilateral connectivity of SA^uni^ neurons has been shown to affect postfasting fructose preference (20), we were wondering if a reduction in SA^uni^ synaptic Fas2 expression would also impact feeding behavior. Cell-specific Fas2 knockdown in SA^uni^ neurons (*R72A10>fas2-RNAi*) resulted in altered microfeeding dynamics indicative of increased fructose consumption (*P* = 0.0496, Mann–Whitney U test; Fig. 4K and SI Appendix, Dataset S5 A-C). While control flies showed no differences in inter-bout intervals (IBIs), defined as the time between consecutive feeding events, when comparing fructose and glucose intake (Fig. 4L; *P* = 0.28, Wilcoxon signed-rank test), *fas2-RNAi* flies exhibited reduced IBIs during fructose consumption but not glucose (Fig. 4M; *P* = 0.02, Wilcoxon signed-rank test). These results suggest that reduced synaptic Fas2 impairs the function of SA^uni^ neurons to effectively stop fructose consumption after feeding, leading to changes in optimized feeding behavior.

### A switch in the direction of CX asymmetry is rare in *Drosophila* brain evolution

Given the observed variability in the level of central brain L-R asymmetry between *Drosophila* species but also among individuals within a population (see Chapter 1), we sought to assess the phylogenetic plasticity of this trait. To this end, we extended our morphological analyses to 16 additional *Drosophila* species spanning five phylogenetic groups and 12 subgroups (Fig. 5B and SI Appendix, Fig. S17). To account for differences in body size between species, we quantified AB-R and AB-L neuropil areas as described previously (see Chapter 1) and compared AB-R and AB-L to distinguish between intraspecific variation and consistent directional asymmetry (two-sided paired Wilcoxon signed-rank test, *P* < 0.05, *P* < 0.01, and *P* < 0.001, n ≥ 8; Fig. 5D and SI Appendix, Fig. S17 and Dataset S6 A-E). We found population-level directional AB lateralization in most analyzed *melanogaster* group species (Fig. 5A, C and D). Unlike the R-directed lateralization (ΔAB/FB > 0) observed in the *melanogaster* subgroup, most other subgroups exhibit L-directed AB asymmetry (ΔAB/FB < 0) with *D. carrolli* (≈ -0.81) showing the highest lateralization index (Fig. 5C). In the transition zone from L- to R-directional asymmetry we observed strongly reduced AB asymmetry in *D. eugracilis* (≈ 0.16, Fig. 5A and D). Among the analyzed *Drosophila* species, an absence of significant AB asymmetry was only observed for *D. repleta* (≈ -0.19, Fig. 5C and D). Taken together, compared to the strong R-directed asymmetry found in the *melanogaster* subgroup (≈ 1.25), the L-directed asymmetry observed in other species analyzed here were generally less pronounced (≈ -0.54) and only absent in rare exceptions.

**Figure 5:**
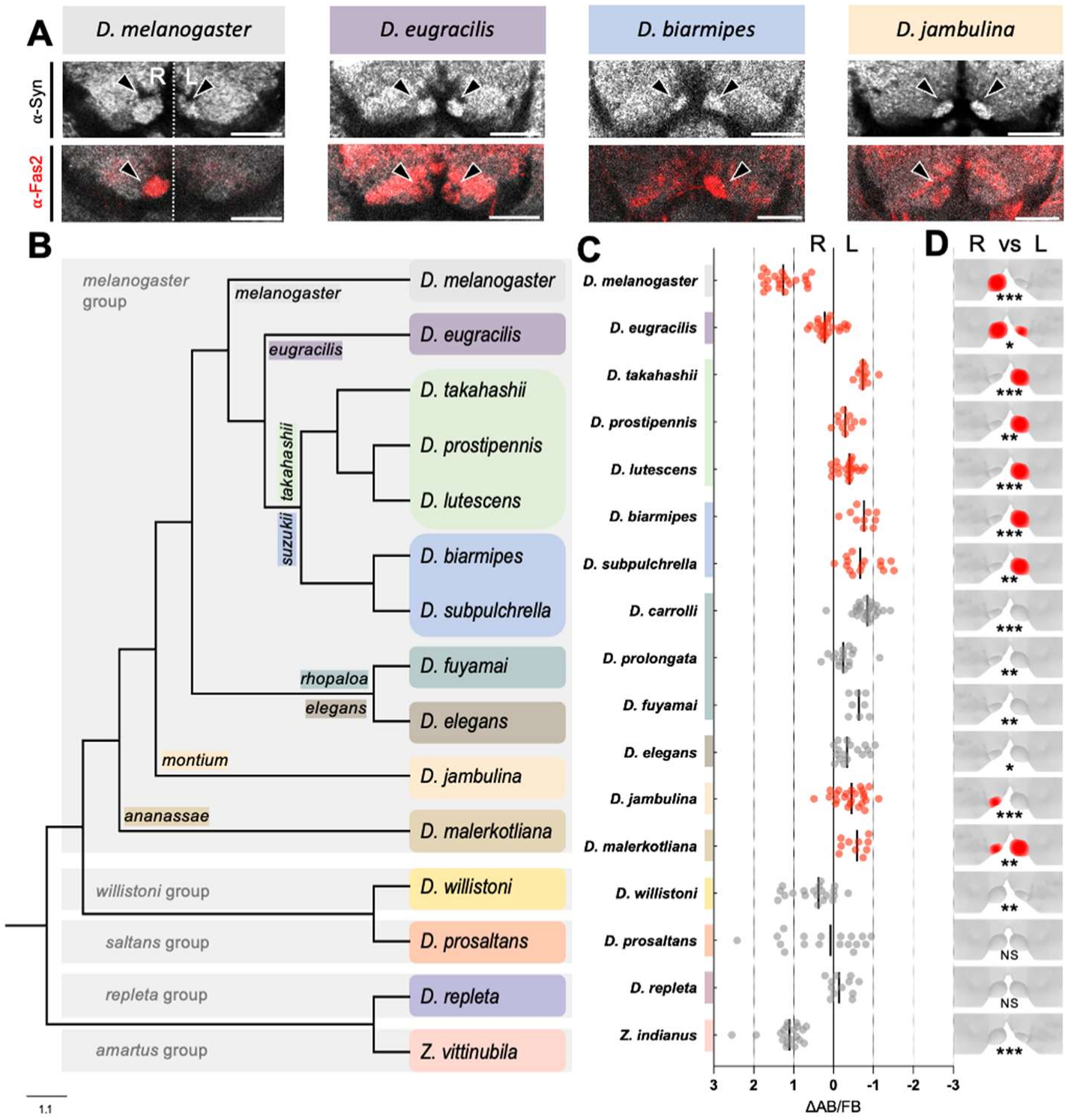
Phylogenetic dynamics of *Drosophila* central brain lateralization. A Organization AB L-R lateralization in various species from the *melanogaster* group. B Species of the genus *Drosophila* are subdivided into groups (gray squares) and subgroups (colored squares). The phylogenetic tree was adapted from (28). Because *Z. indianus* was not included in the source, its phylogenetic position was inferred from the placement of an *amartus* group representative in the original tree. C-D Structural (anti-Syn) and molecular asymmetry (anti-Fas2) of the AB neuropil was analyzed in 17 different species (see SI Appendix, Fig. S17 for representative images of all species including the species shown in). Based on anti-Syn stainings, an asymmetry index (ΔAB/FB) (detailed values in SI Appendix, Dataset S6 A-E), calculation details in Material and Methods) was calculated for each species, allowing assessment in both intra- and inter-species variation in brain asymmetry. Red data points in C and red labelled AB in D indicate presence of Fas2 protein detected by anti-Fas2 antibody staining. Comparison of AB-R versus AB-L neuropils reveals that R-directed asymmetry, as seen in *D. melanogaster,* is less common in the *melanogaster* group. All *melanogaster* group tested species exhibit L/R-directed lateralization. Outside the *melanogaster* group, species exhibit R-directed asymmetry (*D. willistoni, Z. indianus*), antiasymmetry (*D. prosaltans*), or no asymmetry (*D. repleta*) (\**P* < 0.05, \*\**P* < 0.01, \*\*\**P* < 0.001, n ≥ 8, two-sided paired Wilcoxon signed-rank test, detailed statistics in SI Appendix, Dataset S6 A-E). Fas2 expression at the AB is a trait specific to *melanogaster* group species and is often restricted to the larger AB neuropil (n ≥ 8).

Consistent with Fas2 expression patterns observed in species of the *melanogaster* subgroup, in more distant *Drosophila* species Fas2 generally colocalized with the larger AB neuropil, therefore exhibiting lateralized expression when structural asymmetry was present and bilateral expression when asymmetry was absent (SI Appendix, Fig. S17). Two notable exceptions to this pattern were identified in the *melanogaster* group. In *D. malerkotliana* (*ananassae* subgroup), Fas2 is bilaterally expressed despite a clearly lateralized AB (Fig. 5D). In contrast, *D. jambulina* (*montium* subgroup) displayed unilateral Fas2 localization associated with the smaller AB compartment (Fig. 5A and D), indicating that lateralized Fas2 expression and structural L-R differences can occasionally become uncoupled. In addition, although Fas2 expression is common among species of the *melanogaster* group, our data suggest that AB-specific Fas2 expression has been lost at least two times within the *melanogaster* subgroup and the last common ancestor of the *rhopaloa* and *elegans* subgroups.

Outside the *melanogaster* group, we observed that AB asymmetry becomes increasingly diverse (Fig. 5C and D). Directional asymmetry to AB-R is observed in *D. willistoni* (*willistoni* group; ≈ 0.5) and *Z. indianus* (*amartus* group; ≈ 1.15). *D. prosaltans* (*saltans* group) exhibits an anti-asymmetry pattern (min.: -0.95, max.: 2.42), with the direction of asymmetry varying among individuals. *D. repleta*, on the other hand (*repleta* group), showed no clear AB asymmetry (≈ -0.19). Notably, Fas2 in the AB region is absent outside the *melanogaster* group, suggesting that AB asymmetry is an evolutionary older feature of CX architecture than uni- or bilateral Fas2 expression in this compartment (Fig. 5D and SI Appendix, Fig. S17).

## Discussion

Experimental studies on various animal species have shown that brain lateralization improves cognitive performance, suggesting an adaptive advantage (7, 50, 51). Although vertebrates show a wide range of functional and structural L-R differences in cortical and subcortical regions (52–55), missing molecular and cellular markers hinder the analysis about ontogenetic emergence and evolutionary plasticity of brain circuit asymmetries. Here, using the conserved central complex (CX) of *Drosophila*, we investigated how neuronal lateralization is organized and becomes diversified among related species. We show that the asymmetrical body (AB), a lateralized CX connectivity hub in *D. melanogaster,* is present across *Drosophila* species spanning more than 40 million years of evolution (16, 17, 19, 40, 56). While interhemispheric differences in AB synaptic organization are highly dynamic between species, we recognized the direction of L-R asymmetry as a more stable trade. SA^uni^ neurons, a developmental organizer of CX lateralization in *D. melanogaster*, display a similar asymmetrical connectivity in *D. yakuba*. Comparative transcriptomic and regulatory profiling revealed both conserved and divergent layers of SA^uni^ neuronal identity. A shared set of SA^uni^ -associated TFs mediated lateralized connectivity, whereas species-biased transcriptional states diversified synaptic identity. Knockdown of the conserved TFs Grain and Lim1 in *D. melanogaster* SA^uni^ neurons results in a switch of their unilateral to bilateral connectivity pattern, thereby disrupting their unique neuronal identity. Combinatorial TF codes are known to link cell-type specification to axon pathfinding by controlling the expression of guidance receptors and adhesion molecules (34, 39, 57–60). Previous studies have identified Netrin signaling in mediating unilateral axon retraction of developing SA^uni^neurons (19). Activation of the repulsive Netrin receptor Unc-5 on SA^uni^ neurons by lineage-related afferents induces the transition from a transient bilateral to the mature unilateral morphology (19, 20). In developing *Drosophila* motor neurons, *grain* acts upstream of *unc-5* mediated target recognition (58), suggesting a related mechanism in SA^uni^ remodeling (19, 20). Similarly, LIM-homeodomain TFs, including Lim1, are conserved regulators that couple neuronal identity programs to axon guidance and circuit assembly across species (34–37).

Following axon remodeling, SA^uni^ neurons establish synaptic connections not only towards different classes of AB afferent and efferent neurons but also between SA^uni^ neurons, thereby supporting lateralized CX connectivity (20, 30). As Fas2 is only expressed in SA^uni^ neurons after axon remodeling and loss of Fas2 does not affect SA^uni^ morphology but synaptic density, Fas2-mediated homophilic adhesion has been proposed to support AB lateralization via enhanced homotypic connectivity (20). We find that both SA^uni^ core TFs, Grain and Lim1, are required for synaptic Fas2 expression, indicating a combined function in sequential steps of neuronal differentiation. In motor neurons, *grain* regulates Fas2 together with *even-skipped* (*eve*) and *zfh1* (58), whereas *Lim1* has been shown to maintain Fas2 expression in border cells during leg development (61).

The divergence of SA^uni^ neurons between *D. melanogaster* and *D. yakuba* is particularly evident at the level of synaptic signature including Fas2 expression. In *D. melanogaster* synaptic Fas2 depends on the intronic regulatory region *R11F10*, which is both necessary and sufficient for SA^uni^-specific expression. As phylogenetic AB pattern indicates a single loss of Fas2 expression within the *D. melanogaster* subgroup lineage, the loss of upstream regulators would explain Fas2-negative SA^uni^ neurons in *D yakuba*. An alternative explanation is species-specific chromatin accessibility underlying differential expression of synaptic Fas2, as observed in our ATAC-seq analysis. During early AB development, extending SA^uni^ pioneer axons express Fas2, which is downregulated to allow subsequent axon remodeling (20). Reactivation of synaptic Fas2 expression during circuit assembly (20) might have been lost in *D yakuba*. Although a reduction in morphological asymmetry of SA^uni^ neurons has been shown to impact cognitive performance including memory formation and decision making in feeding behavior (19–21), the function of synaptic asymmetry has not been addressed yet. We show that the loss of synaptic Fas2 in SA^uni^ affects efficient feeding behavior, which evolutionary advantage depends on the species-specific lifestyle (62–65). While the shared morphological features of SA^uni^ neurons between *D. melanogaster* and *D. yakuba* raises the possibility that aspects of circuit organization are maintained, it has been shown that conserved neuronal identity does not necessarily imply identical physiological properties or behavioral outputs (66). For example, in molluscs, homologous swim interneurons have distinct roles in generating swim motor patterns (67, 68) and *Drosophila* sexual circuits are composed of a largely conserved set of neuronal cell types, while producing very species-specific mating behaviors (69).

As the AB neuropile has so far only been reported within *Diptera* (14, 23–25, 70), the evolutionary origin might have been linked to the diversification of lineage-related neuron types. In *D. melanogaster*, SA^uni^ neurons are late-born progeny of a CX afferent lineage (71). While SA^uni^ neurons share the same initial bilateral connectivity with sister neurons of the same hemi-lineage, interactions among afferents result in the final unilateral connectivity of SA^uni^ (20). The molecular diversity of SA^uni^ neuronal differentiation we observed between *Drosophila* species might be linked to the characteristic developmental plasticity of this neuron type, thereby supporting species-specific patterns of CX lateralization. Compared to the highly conserved CX organization both developmentally and functionally (14, 24, 72), circuit lateralization via a novel class of afferent neurons might be less constrained in supporting basic central brain computation (73, 74). As developmental plasticity of late-born neurons has been identified as an important mechanism for circuit innovations in mammalian cortex evolution, a process often accompanied by the appearance of novel cell types (75–82), this comparative analysis of central brain lateralization in *Drosophila* described here will expand our understanding of the origin, diversification, and function of brain circuit design.

## Materials and Methods

### Fly stocks and husbandry

Flies were maintained at 25°C on standard cornmeal agar medium. A complete list of all wild-type and transgenic stocks, along with their references, is provided in SI Appendix, Dataset S7 and S8. For immunohistochemical analysis of adult brains, flies of both sexes were selected for dissection 3 to 5 days after hatching. Conditioning was performed on 4- to 9-day-old mixed-sex flies. Feeding behavior was analyzed in 5- to 9-day-old mated females.

### Nomenclature

In the hemibrain dataset, SA1 and SA2 represent the R and L hemispheric counterparts of the same neuronal cell type, respectively (16). Following the approach adopted by (20), we combined these neurons under the name SA^uni^, reflecting their characteristic unilateral projections to the R asymmetrical body (AB-R). In previous studies, these neurons have also been referred to as Janus neurons (48) and H neurons (19).

### Immunohistochemistry

Phosphate-buffered saline (PBS) buffer was prepared by dissolving 75.97 g of NaCl, 12.46 g of Na2HPO4, and 4.14 g of NaH2PO4 in 1 liter of water, and the pH was adjusted to 7.6. A 16% paraformaldehyde (PFA) stock solution was prepared from 0.8 g of PFA, 5 ml of water, and 35 μl of NaOH (1 M). Brains were dissected in PBS buffer and fixed in 4% PFA in PBS for 25 min at room temperature. Samples were washed four times in 0.3% Triton-X in PBS before blocking for 1 hour in 10% goat serum in PBS. Incubation with primary antibodies was performed at 4°C overnight. Samples were washed four times in 0.3% Triton-X in PBS followed by incubation with secondary antibodies overnight at 4°C. Samples were washed four times in 0.3% Triton-X in PBS before mounting in VECTASHIELD (Vector Laboratories) medium. Primary antibodies used for this study were the rat anti-CadN extracellular domain (cells from DN-Ex no. 8, 1:10; Developmental Studies Hybridoma Bank, in-house production), mouse anti-Fas2 (1D4) intracellular domain (1:10, cells from Developmental Studies Hybridoma Bank, in-house production), rabbit anti-GFP (1:1000; Invitrogen) and mouse anti–Syn (3C11, 1:10, cells from Developmental Studies Hybridoma Bank, in-house production). Secondary antibodies used for this study were goat anti-rabbit Alexa 488 (1:500, Invitrogen), goat anti-mouse highly cross-absorbed Alexa 488 (1:500, Invitrogen), goat anti-mouse highly cross-absorbed Alexa 568 (1:300, Invitrogen). and goat anti-rat Alexa 647 (1:500, Invitrogen). All antibodies were diluted in 10% goat serum in PBS at the indicated ratios. All resources are documented in SI Appendix, Dataset S8.

### Fluorescence microscopy

Confocal imaging was performed using a Leica TCS SP5II microscope with a 20× oil immersion and a 40× water immersion objective. Images were processed with ImageJ. Images were acquired at 200 Hz with a resolution of 512 by 512.

### AB area quantification

Fiji (v2.14.0/1.54f, ImageJ) freehand tool was used to select and measure the biggest dorso-ventral cross-section of the AB-R and AB-L neuropils together with the FB area of the same cross-section (anti-Syn signal) to calculate an Asymmetry Index ((ΔAB/FB)*100) where positive values (>0) indicate R-directed asymmetry and negative values (<0) indicate L-directed asymmetry of the AB compartment (all measurements are listed in SI Appendix, Dataset S1A and S6A). Values were plotted using Graph Pad Prism (v10.2.3, GraphPad Software). Intraspecies difference in AB-R and AB-L size was statistically tested with two-sided paired Wilcoxon signed-rank test. Differences in ΔAB/FB among species complexes were first assessed using a Kruskal–Wallis test followed by Dunn’s multiple-comparison test with Benjamini–Hochberg correction. To account for the non-independence of measurements from species belonging to the same complex, we also fitted a linear mixed model with species complex as a fixed effect and species as a random effect. Pairwise comparisons between complexes were performed on estimated marginal means with Benjamini–Hochberg correction. Species-level differences within the melanogaster complex were assessed using a Kruskal–Wallis test followed by Dunn’s multiple-comparison test with Benjamini–Hochberg correction. Within-species left–right differences in AB measurements were tested using two-sided paired Wilcoxon signed-rank tests (SI Appendix, Dataset S1 A).

### Tree visualization and editing

The cladograms are adapted from (28). We customized the tree for each figure using Dendroscope (83) (v3.8.10) and FigTree (v1.4.4; Rambaut, 2012; http://tree.bio.ed.ac.uk/software/figtree/) to adjust layout and visual elements for clarity.

### PhiC31-mediated generation of GAL4/UAS transgenic *D. yakuba*

Transgenic *D. yakuba* carrying 10XUAS-IVS-mCD8::GFP or *R72A10^mel^-GAL4* were generated by WellGenetics, Taiwan. The required vectors pJFRC2-10XUAS-IVS-mCD8::GFP and R72A10-pBPGuw (gifts from G. M. Rubin’s Lab) were microinjected into embryos carrying an attP2 landing site (gift from David Stern’s Lab) for site-specific integration via PhiC31 integrase (84).

### Isolation of SA^uni^ neurons for RNA-seq and ATAC-seq

The *D. melanogaster* split-GAL4 line *R52H03-AD* ∩ *R72A10-DBD* was generated from the *R52H03* and *R72A10* enhancer lines as previously described (16, 27, 29). Adult brain dissociation and FACS were performed using a modified version of a previously described *Drosophila* brain cell isolation protocol (85). Adult brains from 10-day-old flies were dissected in Schneider’s medium (Sigma, S0146) supplemented with 2% filter-sterilized fetal bovine serum (FBS, filter sterilized, Sigma, F4135), and 10–15 brains were pooled per tube in ice-cold medium. After one wash, brains were resuspended in 220 μL of the same medium and digested with collagenase A (2 mg/mL, Sigma, C2674) and DNase I (20 U, New England Biolabs, M0303L) at 37°C for 20 min with agitation (1000 rpm). Enzymatic dissociation was terminated by adding EDTA (pH 7.0) to a final concentration of 5 mM. The cell suspension was passed through a 40-μm cell strainer, incubated on ice for 5 min with 1× 7-amino-actinomycin D (7-AAD, Thermo, 00-6993-50), and immediately subjected to FACS using a BD FACSAria equipped with a 100-μm nozzle. Sorting gates were applied sequentially to exclude debris (SSC-A/FSC-A), doublets and large aggregates (FSC-W/FSC-A), and dead cells, followed by isolation of GFP-positive, 7-AAD-negative neurons. GFP-positive SA^uni^ neurons from multiple tubes were pooled into a single collection tube for downstream analyses.

### SA^uni^ neuron RNA extraction, transcriptome sequencing, and data processing

Total RNA was extracted from *D. melanogaster* FACS-sorted GFP-positive SA^uni^ neurons using the NucleoSpin® RNA Plus XS kit (TaKaRa, 740990.50), with three male and three female biological replicates. Adult whole brains were dissected and processed in parallel as control samples, with three male and three female biological replicates. Libraries were sequenced on an Illumina NovaSeq platform using paired-end 150-bp reads. The sequencing reads were mapped to the *Drosophila* dm6 reference genome (86) using HISAT2 v2.0.4 (87). Aligned reads were quantified with featureCounts (88), and transcript abundance was normalized as RPKM (reads per kilobase of transcript per million mapped reads). Differential expression analysis was performed on raw count data using DESeq2 v1.8.2 (89). Genes with an adjusted P value < 0.05 were defined as differentially expressed genes (DEGs). Upregulated DEGs with a log2 fold change (SA^uni^ neurons versus adult whole-brain controls) > 1 and an RPKM value > 1 in SA^uni^ neurons were defined as SA^uni^ neuron-biased expressed genes. Heatmaps were generated in R using variance-stabilized normalized counts and the pheatmap package (90). Gene Ontology (GO) enrichment analysis of DEGs was performed using the clusterProfiler R package (91), and GO terms with corrected P values < 0.05 were considered significantly enriched. The same analysis pipeline was applied to both *D. melanogaster* and *D. yakuba* SA^uni^ neurons RNA-seq datasets. Reads from *D. yakuba* SA^uni^ neurons labelled with *R72A10^mel^* sequence and adult control whole-brain neuron were mapped to the dyak_r1.05 reference genome; annotations were based on the corresponding FlyBase release and its updated non-melanogaster re-annotation framework (92, 93).

### SA^uni^ neuron ATAC-seq library generation and data processing

For *D. melanogaster*, ATAC-seq libraries were generated from FACS-sorted GFP-positive SA^uni^ neurons (4 samples) using the TruePrepTM DNA Library Prep Kit V2 for Illumina® (Vazyme, TD503). Publicly available ATAC-seq datasets from adult whole brains were downloaded from NCBI BioProjects PRJNA420091(94). For *D. yakuba*, ATAC-seq libraries were generated from FACS-sorted GFP-positive SA^uni^ neurons labelled using the *R72A10^melanogaster^* sequence (4 samples), together with one adult whole-brain control sample, using the same kit (Vazyme); TD501 was used for control inputs of ∼50,000 cells and TD503 for GFP-positive SA^uni^ neuron inputs of 500–1,000 cells. Reads were mapped to the corresponding reference genomes using Bowtie2 v2.2.9(95) with default settings for paired-end reads, with *D. melanogaster* reads aligned to dm6 and *D. yakuba* reads aligned to dyak_r1.05. Mapped reads were filtered by mapping quality (-q 30) using SAMtools v1.11(96). BAM files were processed with deepTools v3.3.1(97) to generate normalized signal tracks using bamCoverage --normalizeUsing RPKM. Peaks were called using Genrich v0.6.1 (https://github.com/jsh58/Genrich) with the parameters -j -y -r -a 10. Signal tracks were visualized using pyGenomeTracks v3.0 (98, 99).

### SA^uni^ neuron-specific CREs identification, accessible status, and conservation

To identify SA^uni^ neuron candidate CREs, a common filtering framework was applied to the processed ATAC-seq peaks from both *D. melanogaster* and *D. yakuba*. Peaks with a score ≥ 200 that were reproducibly detected in at least three SA^uni^ neuron biological replicates were first retained as candidate CREs (750 CREs in *D. melanogaster* and 1241 CREs in *D. yakuba*). Regions overlapping peaks detected in the adult whole-brain control dataset were subtracted from the candidate CREs. Adjacent peaks separated by less than 500 bp were merged, and only regions longer than 50 bp were retained. Finally, we got 650 candidate SA^uni^ neuron-specific CREs in *D. melanogaster* and 830 candidate SA^uni^ neuron-specific CREs in *D. yakuba*. CREs with positive ATAC-seq signal (score > 200) in at least three biological replicates were classified as highly accessible; all others were classified as inaccessible. Two CREs from different species were considered homologous when the aligned proportion between them exceeded 20%. Homologous CRE pairs were defined as conserved CREs if both elements were classified as highly accessible. *D. eugracilis* was used as an outgroup to infer the evolutionary changes in SA^uni^ neuron-specific CREs between *D. melanogaster* and *D. yakuba*, using the reference genome ASM1815383v1(100).

### Hi-C library preparation, data processing, and Hi-C contact calculation

In *D. melanogaster*, Hi-C libraries were generated from a FACS-sorted GFP-positive SA^uni^-enriched neuronal population labeled by R72A10-GAL4 to obtain sufficient input material, with whole adult heads used as controls (PRJNA1423774). Hi-C data were processed using HiC-Pro (101), including read mapping, filtering, correction, and contact matrix generation. Paired-end reads were mapped independently to either the wild-type genome or the corresponding in silico-generated mutant genome using Bowtie2 with default HiC-Pro parameters. Valid interaction pairs were used to generate raw and ICE-normalized contact matrices at 5-kb resolution, which was used for all subsequent Hi-C contact analyses. Genomic bins were classified based on overlap with SA^uni^ neuron-specific enhancers, gene bodies, or neither category.

### Identification of SA^uni^-specific enhancer–gene links

We defined putative SA^uni^ enhancer–gene links by requiring high contact frequency between SA^uni^-specific enhancer bins and gene bins in the SA^uni^-enriched sample (contact count > 35) and a ≥5-fold higher contact frequency than in the whole-head control. Candidate enhancer–gene interactions were defined as contacts (102, 103) between enhancer-overlapping and gene-overlapping bins with a contact frequency >35 in SA^uni^ neurons and at least five-fold enrichment relative to controls. 926 of the 1,844 SA^uni^ neuron–biased genes were linked to at least one SA^uni^-specific CRE through SA^uni^-enriched contacts, whereas the remaining 918 SA^uni^-biased genes lacked such links under our thresholds.

### dN/dS analysis of SA^uni^-biased transcription factors

To assess whether SA^uni^-biased transcription factors show evidence of accelerated protein-coding evolution, we retrieved precomputed dN/dS estimates from flyDIVaS melanogaster subgroup dataset for genes represented in this database (104). Transcription factor genes were grouped according to their SA^uni^-biased expression status as shared SA^uni^-biased TFs, *D. melanogaster*-biased SA^uni^ TFs, D. yakuba-biased SA^uni^ TFs, or other genes. Gene identifiers were matched to flyDIVaS entries using FlyBase gene symbols or gene IDs, and genes without available flyDIVaS dN/dS estimates were excluded from this analysis. Notably, several functionally tested candidate TFs, including *grain* and *Lim1*, were not available in flyDIVaS and were therefore not included in the dN/dS comparison. Differences in dN/dS distributions among groups were evaluated using the Kruskal–Wallis test followed by pairwise Wilcoxon rank-sum tests with multiple-testing correction where applicable.

### Gene Ontology, phenotype enrichment, and motif analysis

Gene Ontology analysis was performed using Metascape with default parameters(105). The *D. yakuba* annotated genes were converted to *D. melanogaster* orthologs, where duplicates were found; they were re-labelled in the annotation, and the duplicate ID was added to the GO term dataset. ModPhEA (33) was used to carry out phenotype enrichment analysis. TF motif enrichment analysis was performed with the AME (41) with whole rest *Drosophila* genome sequences as background, and individual motif occurrences were identified using FIMO (106) with a p-value threshold of *P* < 0.0001 (Fisher’s exact) from the MEME website.

### Quantification of bilateral SA^uni^ phenotypes

Projection phenotypes following *grain* and *Lim1* knockdown were classified into two categories: unilateral innervation (signal detectable only in AB-R) and bilateral innervation (signal detectable in both AB-R and AB-L). Statistical significance was first assessed using a Chi-square test, followed by pairwise Fisher’s exact test with Bonferroni correction for multiple comparisons (\**P* < 0.05, \*\**P* < 0.01, \*\*\**P* < 0.001). All statistical analyses and data visualization were performed using GraphPad Prism (v10.2.3, GraphPad Software).

### Immunofluorescence intensity measurements

Regions of interest (ROIs) were manually delineated using the freehand selection tool in Fiji (v2.14.0/1.54f, ImageJ), based on the GFP signal labeling SA^uni^ neurons, using consistent anatomical criteria. For each sample, Fas2 antibody immunofluorescence signal was measured within the ROI (AB-R) and within a background region positioned ventrally to the ROI. The background region was defined in the same optical plane, lacked specific signal, and was matched in size to the ROI. Raw integrated density (RawIntDen) values, defined as the sum of pixel intensities with a selected area, were obtained for both regions. Background-corrected fluorescence intensity was calculated for each brain using the formula: ΔF/F0 = (ROI − background) / background. Data visualization and statistical analyses were performed using GraphPad Prism (v10.2.3, GraphPad Software) and are presented as dot plots with the median indicated. Data distribution was assessed and found to be non-normal; therefore, statistical significance was evaluated using the Kruskal–Wallis test followed by Dunn’s multiple comparisons test or the two-tailed Mann–Whitney test (\**P* < 0.05, \*\**P* < 0.01, \*\*\**P* < 0.001), \*\*\*\**P* < 0.0001), as appropriate. The number of samples (n) is indicated in the corresponding figure legends.

### Identification of distinct regulatory enhancers controlling *Fas2* expression in whole brain and SA^uni^ neurons

Based on the Hi-C analysis described above, we next identified candidate *Fas2* regulatory enhancers by combining chromatin accessibility with enhancer–promoter contact information. Genomic fragments showing high accessibility (ATAC-seq peak score > 500) and strong Hi-C interactions with *Fas2* (contact frequency > 10) in the whole *D. melanogaster* head sample were defined as whole-brain *Fas2* enhancers, yielding 14 Fas2_WB enhancers. SA^uni^ neuron-specific *Fas2* enhancers were defined as accessible fragments showing specific or biased Hi-C contacts in SA^uni^ neurons relative to the whole-head sample, with a contact frequency > 10 in SA^uni^ neurons and at least ten-fold enrichment over the control sample. Based on these criteria, 9 SA^uni^ neuron-specific *Fas2* enhancers were identified in *D. melanogaster* (SI Appendix, Dataset S4A).

### CRISPR/Cas9-mediated deletion of R11F10 in *D. melanogaster (fas2^ΔR11F10^)*

A CRISPR/Cas9 approach was used to generate a full-length deletion of the CRM R11F10 (FlyBase ID: FBsf0000161752). Two sgRNAs targeting the 3′ (X: 4,175,188–4,175,210 [−]; ATAGACCGGTTTGAATGGAGCGG) and 5′ (X: 4,179,061–4,179,083 [+]; ATGCGGTTGTCATTGGACAAGGG) regions were designed using the DRSC Find CRISPR tool (107) and cloned into pCFD5 (108). The sgRNA construct was integrated at the attP2 site via PhiC31-mediated transgenesis. Transgenic flies were crossed to vas-Cas9 (BDSC, no. 52669) to induce deletion, and stable lines were established using standard balancer crosses. Genomic DNA from candidate flies was screened by PCR using primers flanking the target region (forward: CCGTTTGGTCCAGCGAGTAT; reverse: TCGCATGCAATTGATAAGCCG). The deletion allele produced a 623 bp fragment compared to the 4.5 kb wild-type product and was confirmed by Sanger sequencing. Two independent *fas2^ΔR11F10^* lines were generated; one (*fas2^Δ^R11F10-G3-6*) was used in this study.

### Fly injections

A GC 100-10 glass capillary was prepared with a needle puller, and the tip of the capillary was ground at an angle of 12° for ∼30 s using a capillary grinder. The capillary was then connected to a 10-ml injection syringe and rinsed several times with acetone. Embryos of the nanos-phiC31;;attP2 genotype (BDSC, no. 99002) were prepared for the injections by rinsing them in chlorine solution (1:1 DanKlorix and tap water) and arranging them in rows on coverslips coated with cello adhesive and submerged in H10S oil (Arkema). Empty plasmid pCFD5 was extracted from bacterial strain DB3.1 and injected into the embryos in buffer solution [0.77 ml Na_2_HPO_4_ (1 M), 0.22 ml NaH_2_PO_4_ (1 M), 3.728 g KCl, and fill up with water to a total volume of 1 liter] and phenol red. Injected embryos were immersed in H3S oil (Arkema). Hatching larva was collected and transferred to standard food medium (all the resources used are documented in SI Appendix, Dataset S8).

### Satiety-dependent fructose drive

Flies were sorted for the correct genotype prior to experiments (experimental group: *w^1118^ / y^1^,v^1^; R72A10-exA, 13x lexAop-mCD8GFP / + ; R72A10-GAL4 / UAS-fas2-RNAi*; control group: *w^1118^ / y^1^,v^1^ ;R72A10-lexA, 13x lexAop-mCD8GFP / + ; empty-GAL4 / UAS-fas2-RNAi*. Flies were fasted for 30 h at 29 °C on 1% agarose. All animals were mated females aged 6–9 days at the time of testing and were handled according to the protocol described in (48). For the two-choice assay, one electrode of each flyPAD (109) arena was loaded with 3 µl of 1% agarose containing 50 mM glucose, and the other with 3 µl of 1% agarose containing 50 mM fructose. Flies were introduced individually into the arenas by mouth aspiration.

### Interactions with each food source were recorded over a period of 1 h

To quantify the microstructure of feeding behavior, flyPAD output data were extracted, compiled, and processed in RStudio. For statistical analysis, comparisons within groups (glucose vs. fructose) were performed using the Wilcoxon signed-rank test (paired), while comparisons between groups for each substrate were conducted using the Mann–Whitney U test. P-values were adjusted for multiple comparisons using the Bonferroni correction applied per measurement. Data visualization and statistical plotting were performed using GraphPad Prism (v10.2.3, GraphPad Software).

### Data availability

RNA-seq, ATAC-seq and HiC-seq data generated during this study are available on NCBI under accession ID PRJNA1463162 (https://dataview.ncbi.nlm.nih.gov/object/PRJNA1463162?reviewer=lnmep3ttnamdtajop5n4c5r28g). Data from the *Drosophila* behavioural experiments, including the associated datasets, have been deposited in Zenodo (https://doi.org/10.5281/zenodo.22273426).

### Code availability

Code used to perform the analyses described in this paper is available on GitHub: anonymous.4open.science/r/Drosophila-Central-Brain-Asymmetry-D624.

## Acknowledgements

We thank L. Timaeus and W. Kallina for their initial histological analysis of various *Drosophila* species. Special thanks to N. Gompel for fruitful discussions and for providing valuable *Drosophila* stocks. Many thanks to D. Bartel, A. Grimm, S. Ilgerl and A. Litin for excellent technical support throughout the project. We thank all members of the Hummel lab for stimulating discussions and critical comments on the manuscript.

