## Supplementary file for "Cellular Identity and Evolutionary Dynamics of Drosophila Central Brain Asymmetry"

Thomas Hummel
Email: thomas.hummel@univie.ac.at
Qi Zhou
Email: zhouqi1982@zju.edu.cn


**This PDF file includes:**

Figures S1 to S17
Legends for Datasets S1 to S8

### Supplementary Figures

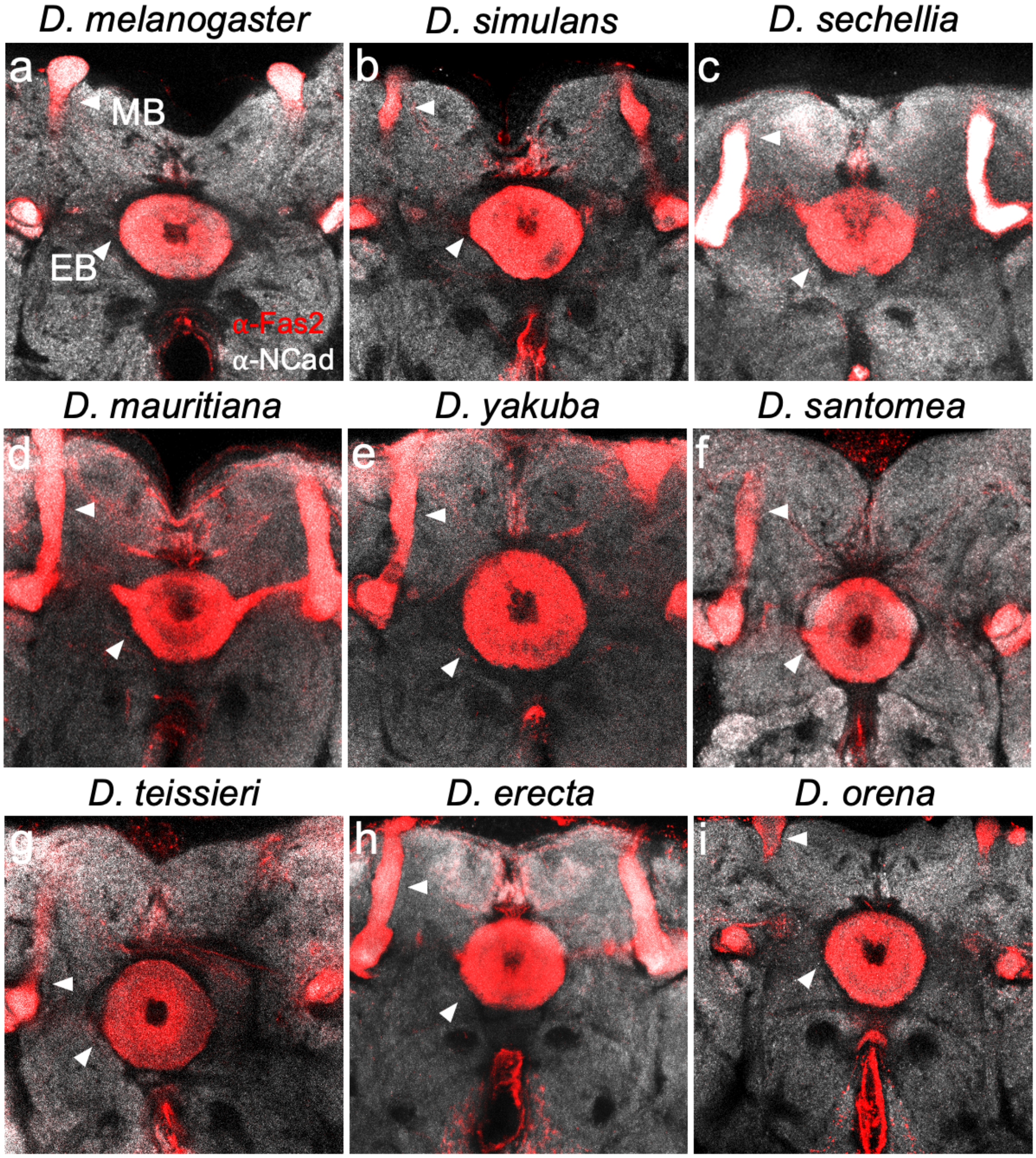


**Supplementary Fig. 1. Immunohistochemical detection of Fas2 protein in the central brain of nine *Drosophila* species from the *melanogaster* subgroup.** Fas2-specific antibodies consistently label the Mushroom Bodies (MB; upper arrowhead) and Ellipsoid Body (EB; lower arrowhead) across all species, confirming conserved expression in these neuropil regions. The absence of Fas2 signal in the AB is therefore not due to species-specific epitope changes.

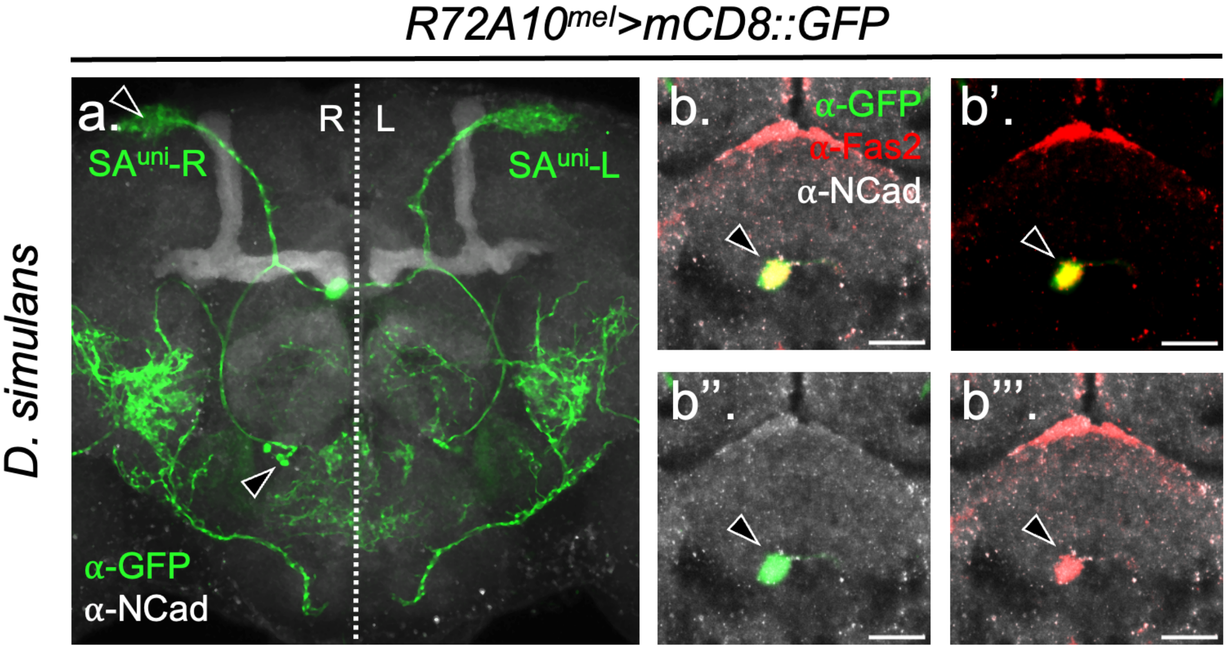



**Supplementary Fig. 2. In *D. simulans* $R72A10^{mel}$*-GAL4* labeled a bilateral cluster of SLP-AB neurons exhibiting unilateral AB-R innervation in the presence of synaptic Fas2 expression. a.** Transgenic line of *D. simulans* containing the $SA^{uni}$ reporter *R72A10-GAL4* of *D. melanogaster* labels a bilateral cluster of SLP-AB projection neurons with all morphological features of $SA^{uni}$ neurons including **b.** unilateral AB-R connectivity and synaptic Fas2 expression. Anti-Ncadherin (a-NCad) was used as a neuropil marker, labeling most brain regions except for the AB. Arrowheads in **a.** indicate dendrite and cell body positions and in **b.** AB neuropils. Scale bar: 20 μm.

**Immunohistochemical detection of Fas2 protein in the central brain of nine *Drosophila* species from the *melanogaster* subgroup.** Fas2-specific antibodies consistently label the Mushroom Bodies (MB; upper arrowhead) and Ellipsoid Body (EB; lower arrowhead) across all species, confirming conserved expression in these neuropil regions. The absence of Fas2 signal in the AB is therefore not due to species-specific epitope changes.

R72A10⋂R52H03-Gal4>GFP

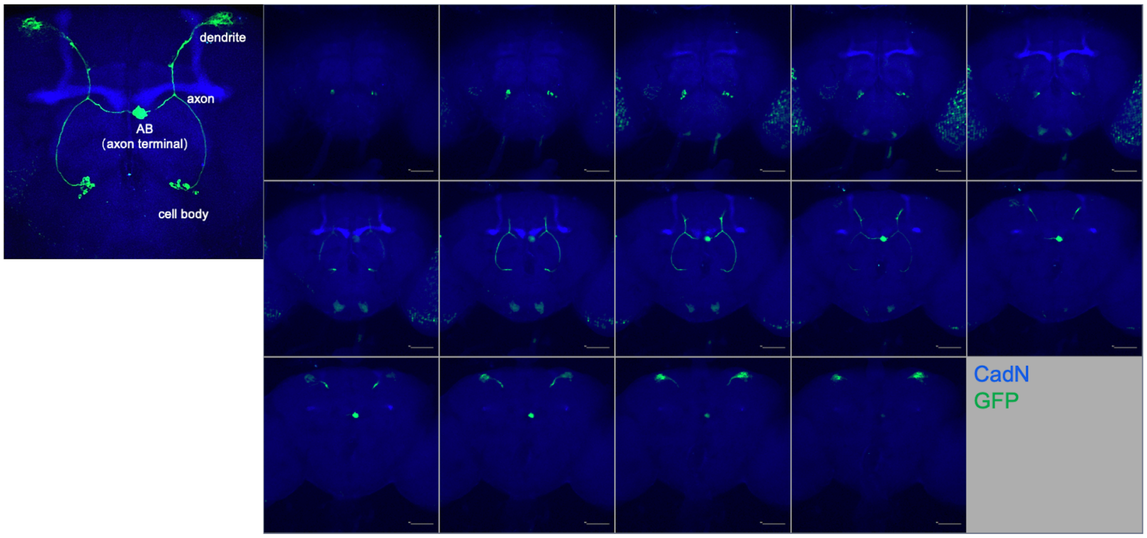


**Supplementary Fig. 3. Front view of a 3D rendering of a confocal stack showing the expression pattern of *D. melanogaster* split-Gal4 based on *R72A10*-GAL4 and *R52H03*-Gal4**

*R72A10*-GAL4 and *R52H03*-Gal4 labelled neurons with GFP signals, and their overlapped neurons - $SA^{uni}$ neurons. Scale bar, 10um.

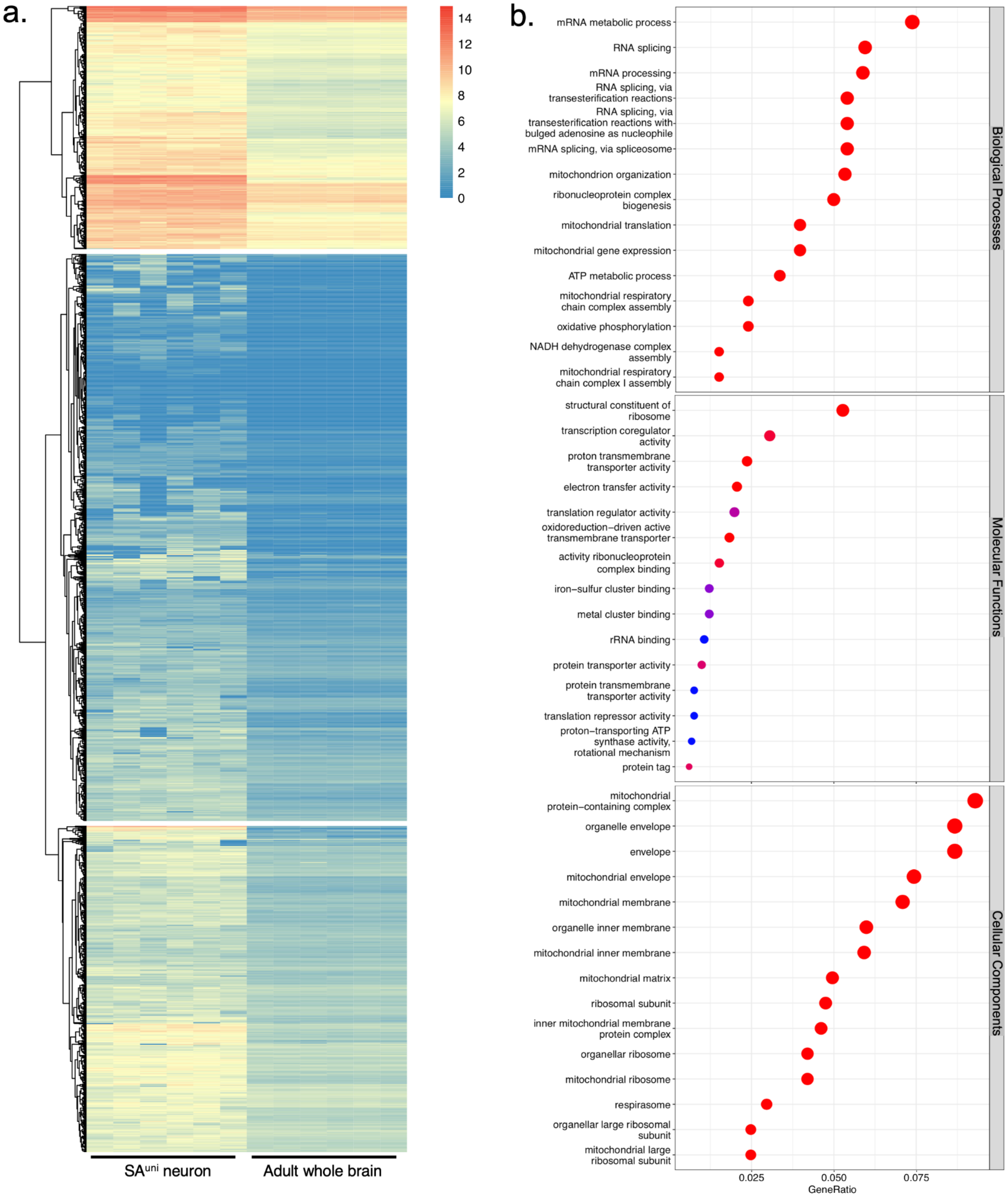



**Supplementary Fig. 4. *D. melanogaster* $SA^{uni}$ neuron–biased genes and GO terms associated with these genes.**

**a.** Heatmap shows the expression level of $SA^{uni}$ neuron–biased genes, from left to right columns are $SA^{uni}$ neuron samples, adult whole brain samples (n = 6, 6). **b.** Dot plot summarizes gene ratios and p-values for the most significant GO biological process terms associated with the $SA^{uni}$ neuron–biased genes.

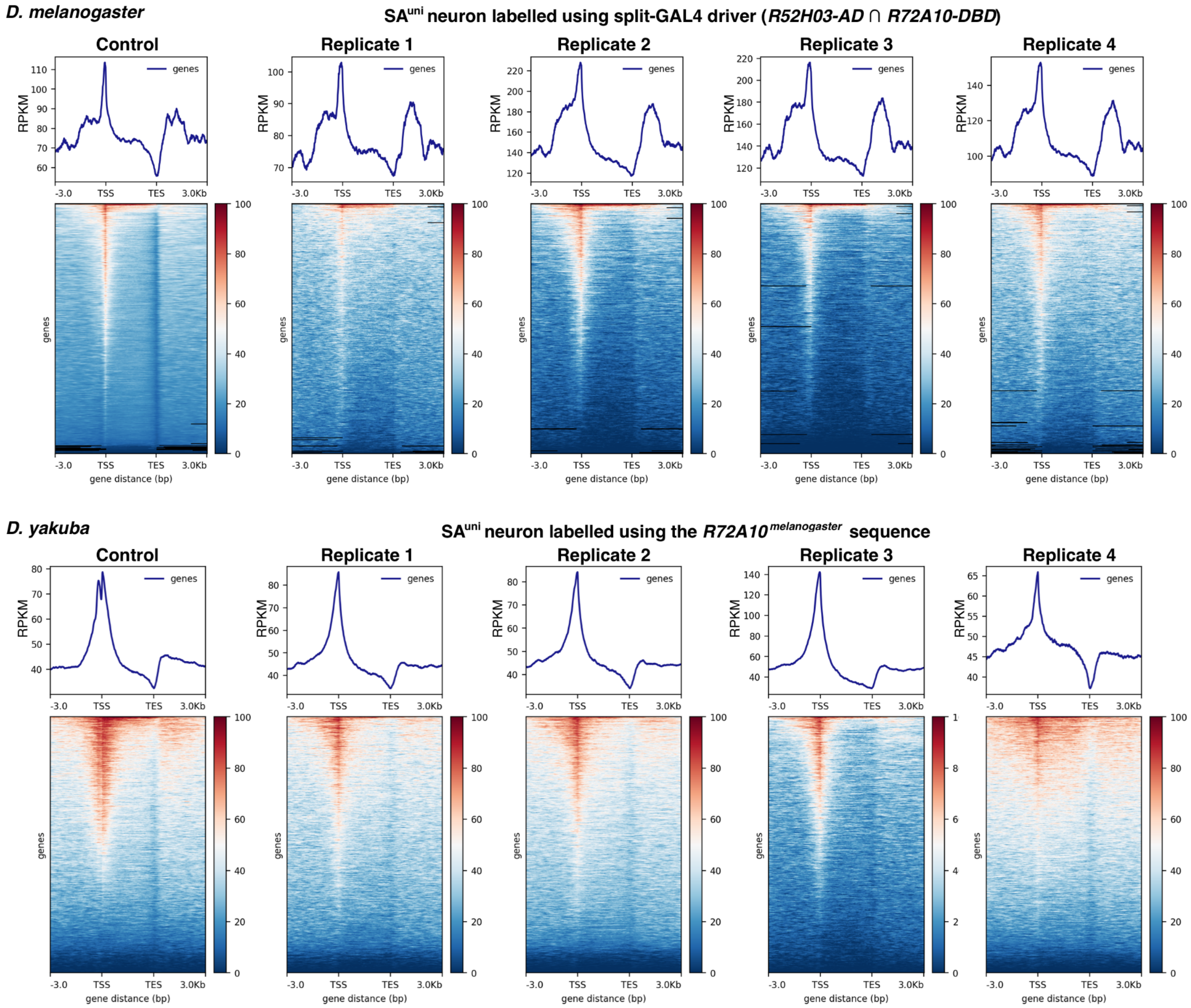


**Supplementary Fig. 5. Profiling of chromatin dynamics in *D. melanogaster* and *D. yakuba* $SA^{uni}$ neurons.**
Read density profiles showing average signal intensities (RPKM) around TSSs in the genome for whole brain neurons (the control sample, n=1) and $SA^{uni}$ neurons (GFP-positive, n=4) ATAC-seq data.

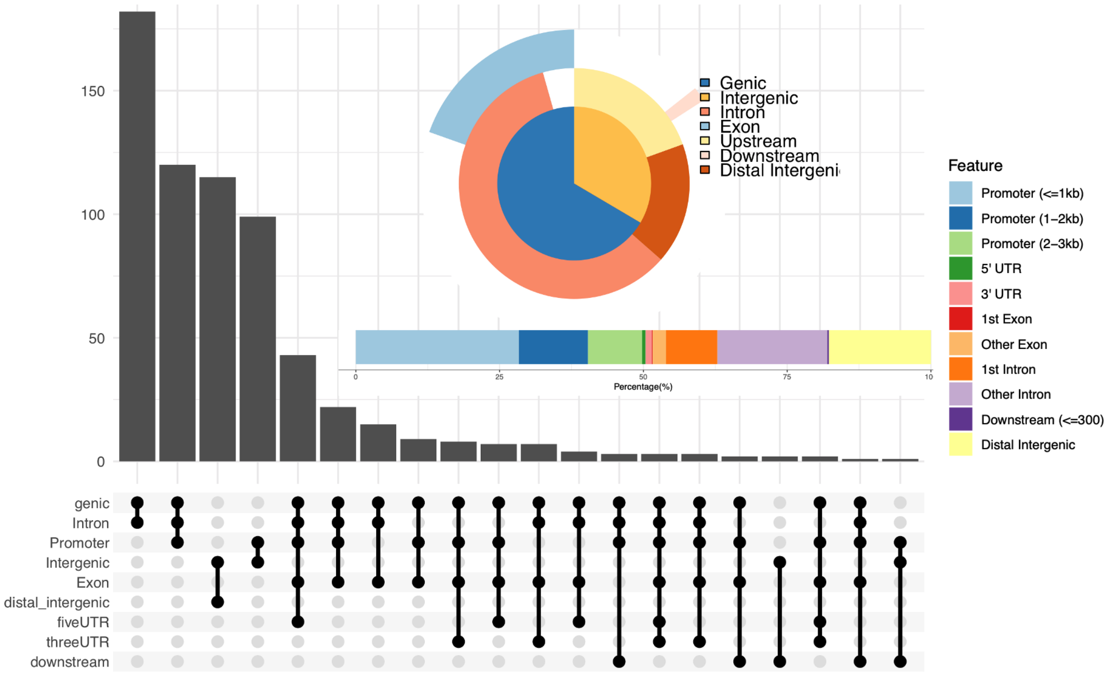


**Supplementary Fig. 6. *D. melanogaster* $SA^{uni}$ neuron-specific regulatory elements feature distribution**

The features of 650 *D. melanogaster* $SA^{uni}$ neuron-specific regulatory elements are shown with histograms, Venn pie, and upset plots.

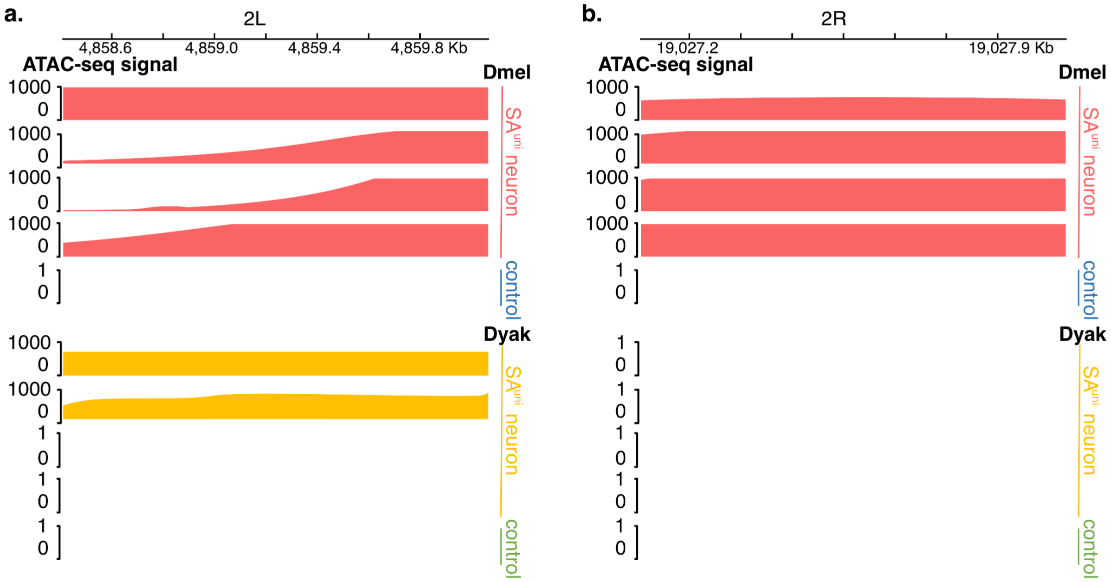


**Supplementary Fig. 7. ATAC-seq signal intensity of R72A10 and R52H03 across species**

The *D. melanogaster R72A10* (a) and *R52H03* (b) ATAC-seq signal intensity in *D. melanogaster* $SA^{uni}$ neurons and the remaining whole brain neurons, and the sequences homologous fragments ATAC-seq signal intensity in *D. yakuba*.

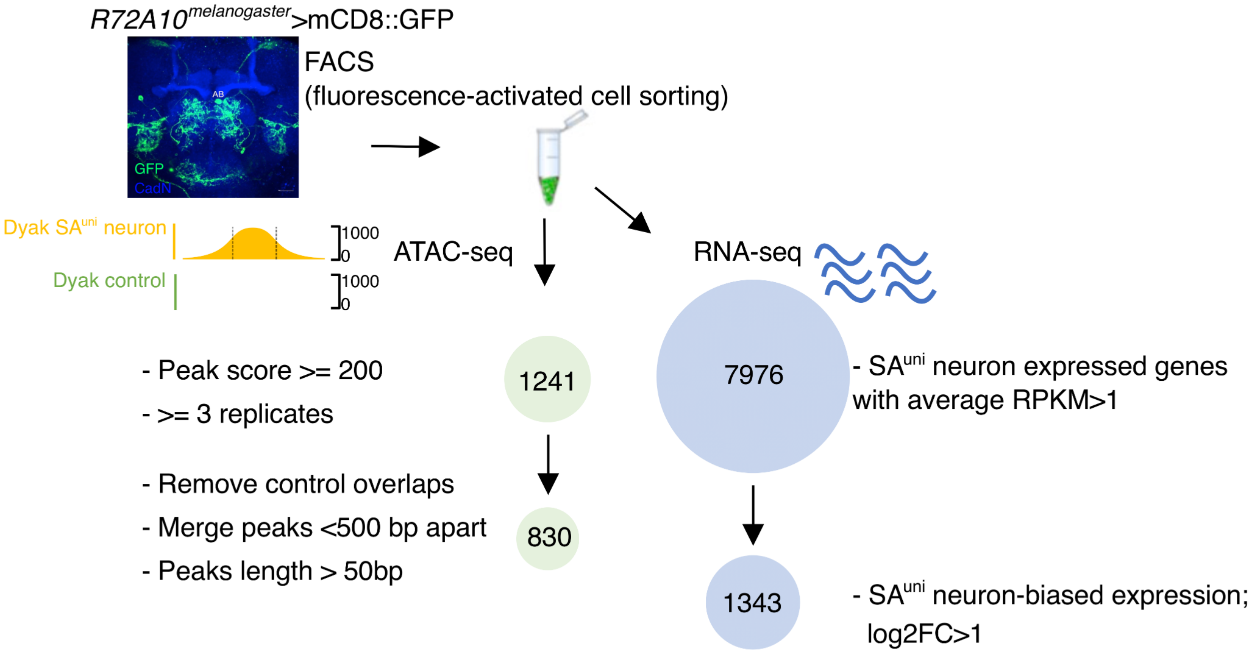



**Supplementary Fig. 8. *D. yakuba* $SA^{uni}$ neuron-specific enhancers and $SA^{uni}$ neuron-biased genes analysis pipeline.**

*D. yakuba* brains were dissected to obtain FACS-sorted GFP-positive $SA^{uni}$ neurons driven by the *D. melanogaster* R72A10 sequence. ATAC-seq, RNA-seq were then performed on these neurons for specific enhancers, transcriptome.

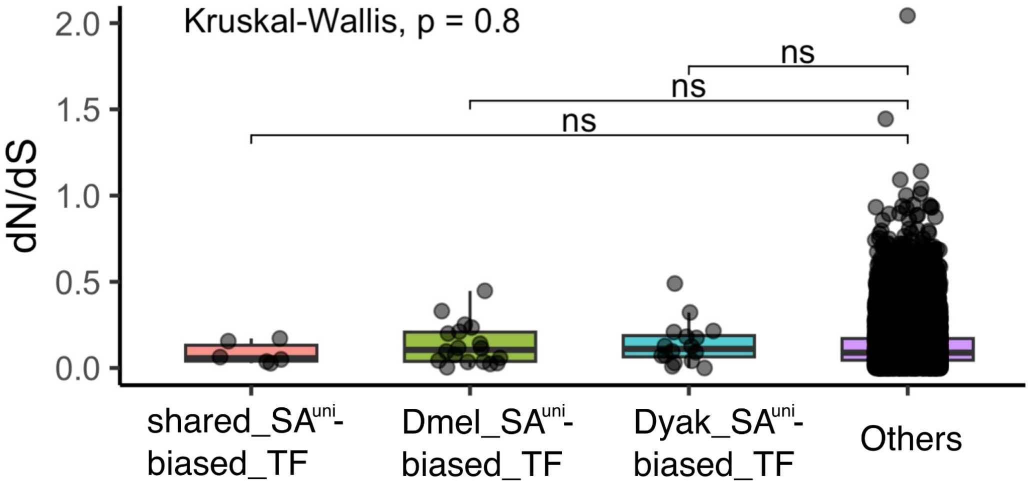


**Supplementary Fig. 9. Comparison of dN/dS ratios among $SA^{uni}$-biased TF groups.** dN/dS ratios were compared among shared $SA^{uni}$-biased TFs, *D. melanogaster*-specific $SA^{uni}$-biased TFs, *D. yakuba*-specific $SA^{uni}$-biased TFs, and other genes. No significant group-level difference was detected by Kruskal–Wallis test ($p = 0.8$), and pairwise Wilcoxon comparisons between each $SA^{uni}$-biased TF group and Others were not significant.

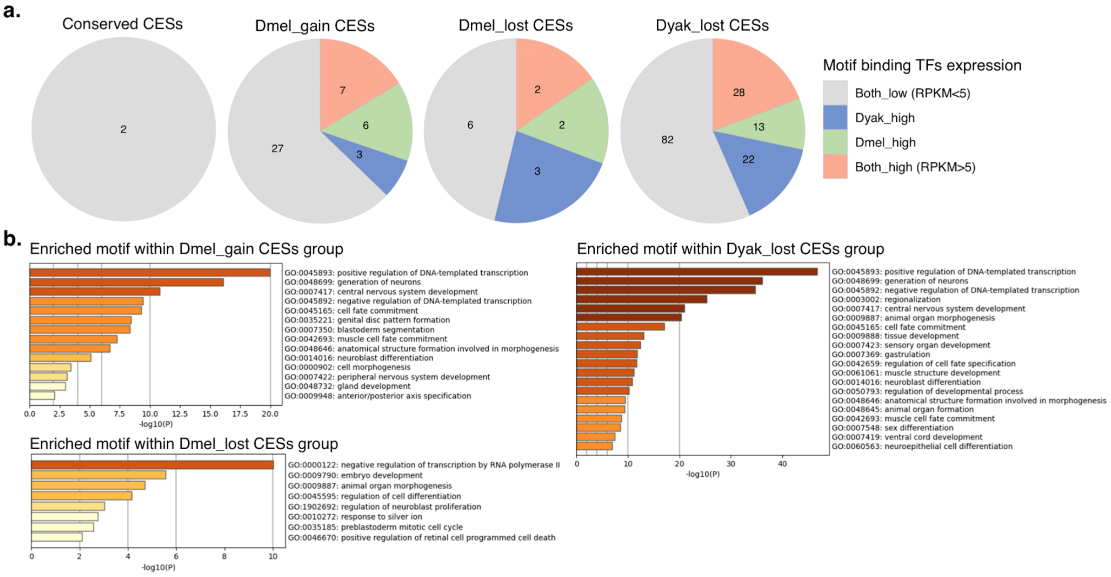


**Supplementary Fig. 10. *D. melanogaster* and *D. yakuba* $SA^{uni}$ neurons enriched motifs.**

**a.** Summary of *D. melanogaster* and *D. yakuba* - gained/lost $SA^{uni}$ neuron-specific CESs predicted enriched motif occurrences and expression level of binding transcription factors. **b.** Enriched motif within different groups related to GO terms.

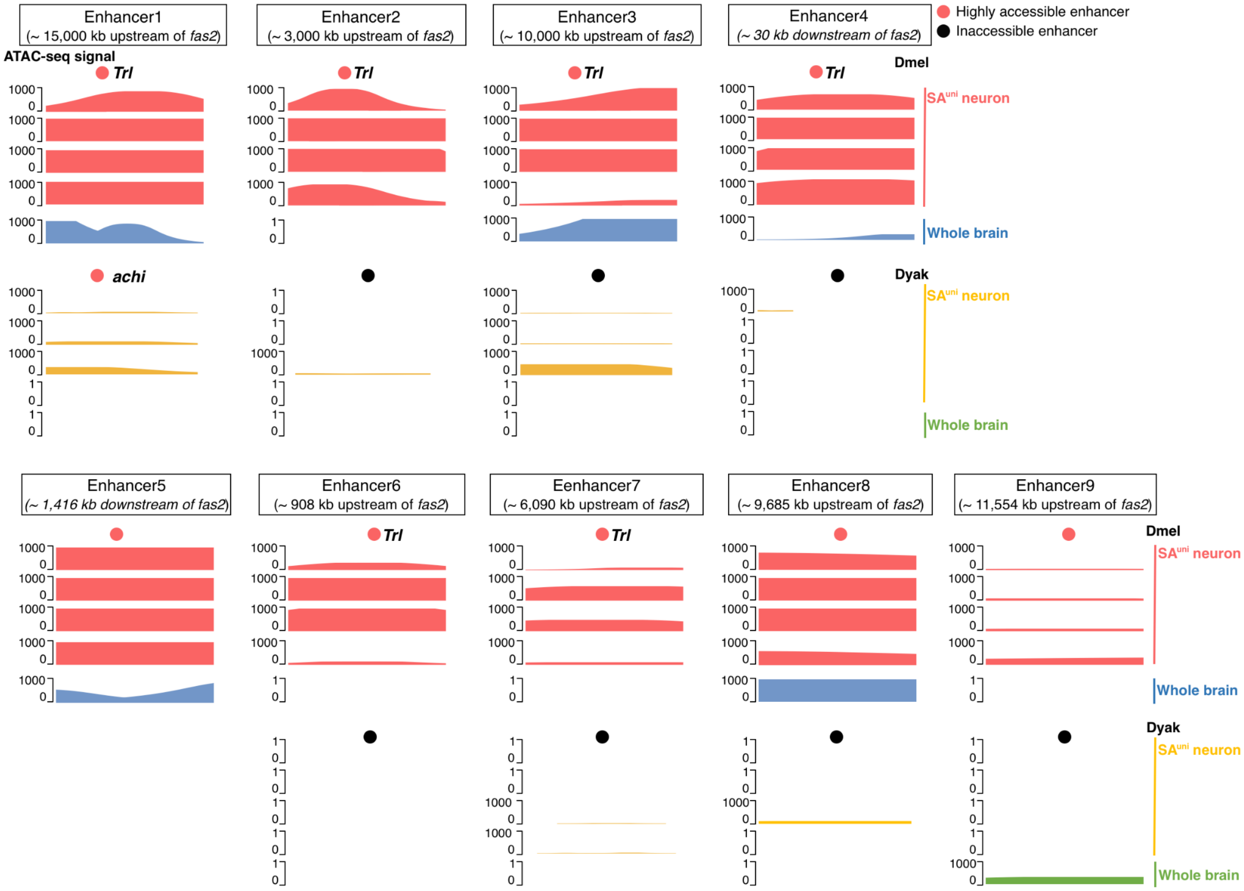



**Supplementary Fig. 11. *D. melanogaster* $SA^{uni}$ neuron-specific *fas2* enhancer accessibility and its orthologous sequence in *D. yakuba***

The identified 9 *D. melanogaster* $SA^{uni}$ neuron *fas2* enhancers accessibility and their orthologous regions accessibility in *D. yakuba*, most of which are inaccessible in *D. yakuba*. The $SA^{uni}$ neuron highly expressed (RPKM>5) pioneer/pioneer-like factors *Trl* or *achi* involved within these regions are listed.

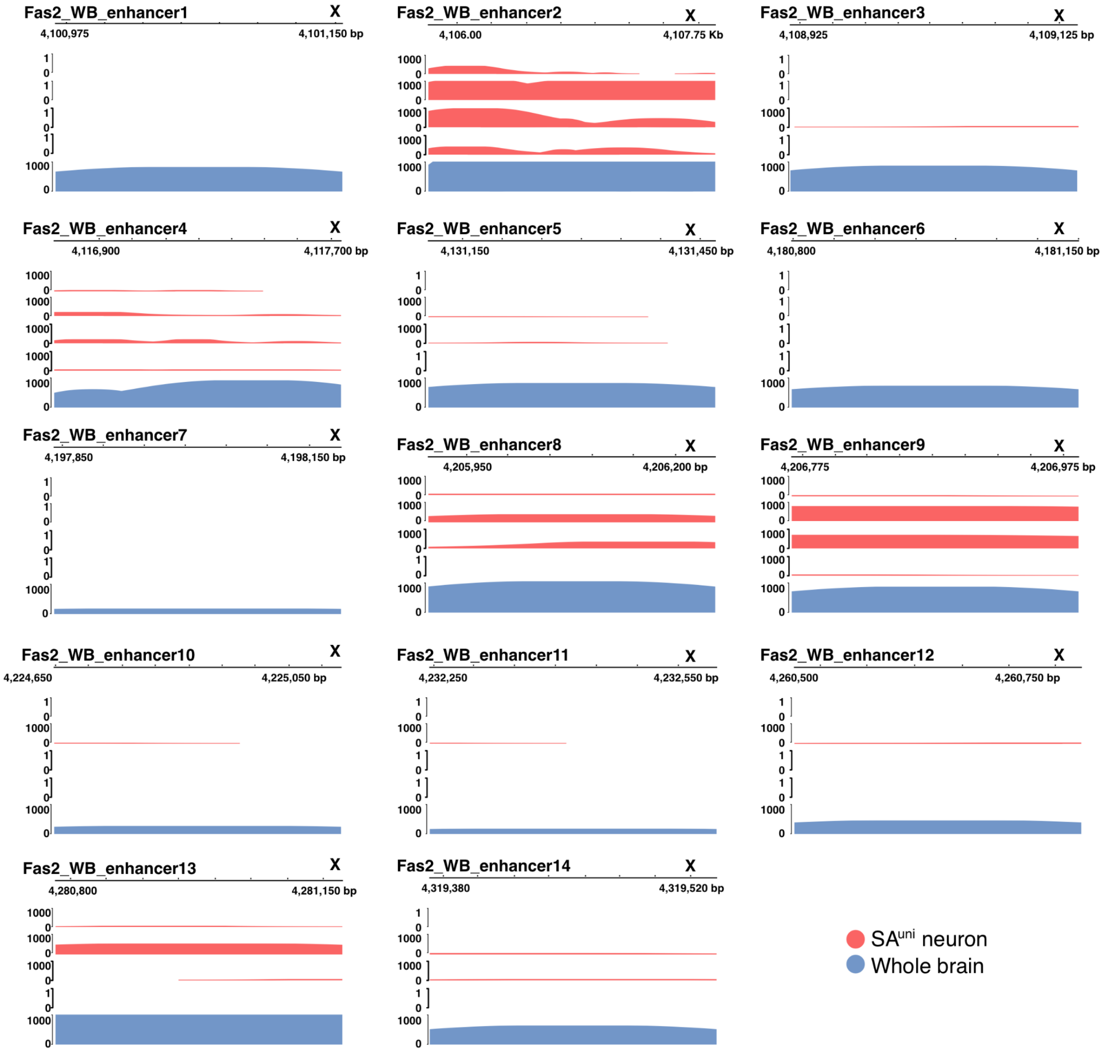


**Supplementary Fig. 12. *D. melanogaster* whole brain *fas2* enhancer accessibility**
The identified 14 *D. melanogaster* whole brain *fas2* enhancers are all located on X of the genome; these sequences ATAC-seq signal in *D. melanogaster* $SA^{uni}$ neurons and whole brains are shown in red and blue colors.

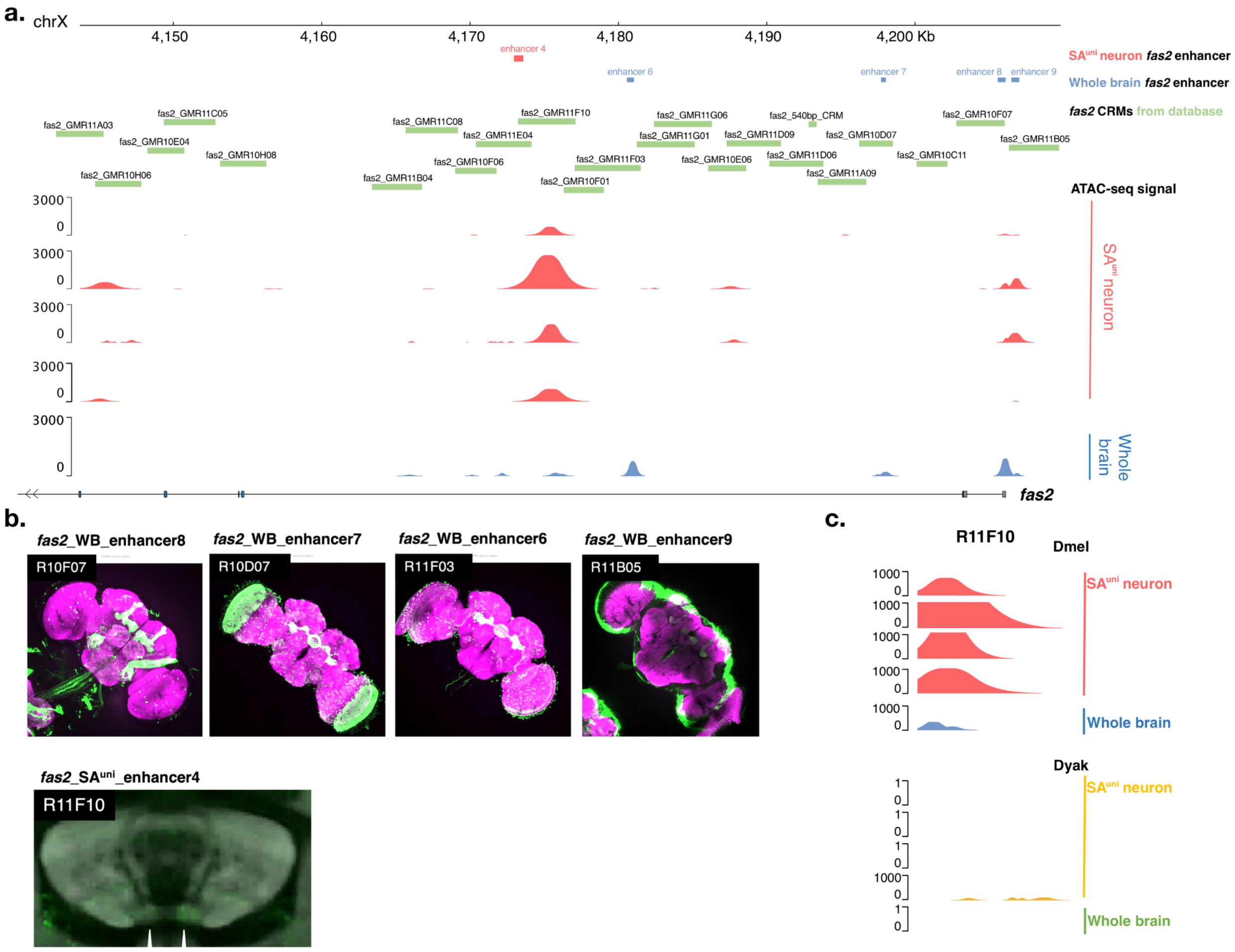


**Supplementary Fig. 13. *D. melanogaster fas2* CRMs distribution and used as GAL4 drivers for neuron visualization.**

**a.** *fas2* enhancers of $SA^{uni}$ neuron (red blocks) or the rest of the whole brain neuron (blue blocks) distribution predicted in this study, and relative position to *fas2* CRMs from the REDfly database. **b.** *fas2* CRMs drive GFP signal expressed in specific neurons, and *overlap* with *fas2* enhancers predicted in this study.

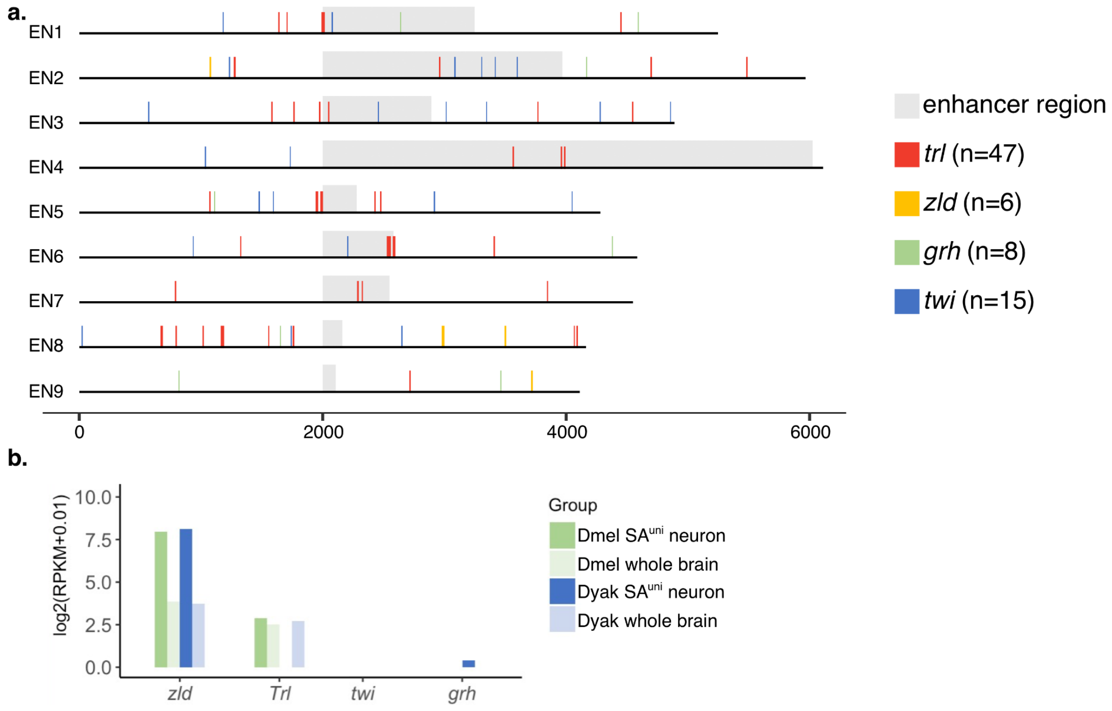


**Supplementary Fig. 14. Predicted pioneer factor motif occurrences in $SA^{uni}$ neuron-specific *fas2* enhancer of *D. melanogaster* and pioneer factor expression between species**

**a.** The grey bar represents the enhancer regions, and the extended line represents the upstream and downstream 2kb regions of each enhancer. The modules of different colors on the line represent different pioneer factor motifs. **b.** Pioneer factor expression level in *D. melanogaster* and *D. yakuba*. *Drosophila* species abbreviation used in this figure: Dmel: *D. melanogaster*, Dyak: *D. yakuba*.

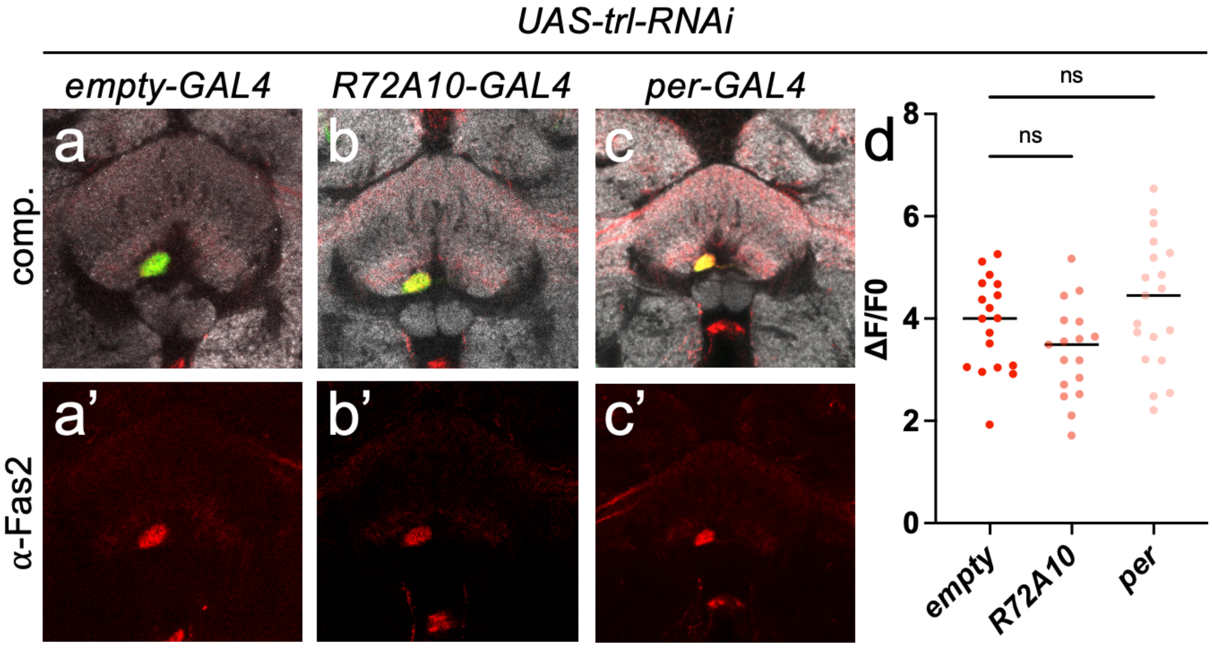



**Supplementary Fig. 15: SAuni-specific knockdown of the pioneer transcription factor Trl.** Trl knockdown in SAuni neurons was achieved using the GAL4/UAS system with either R72A10-GAL4 (**b**) or per-GAL4 (**c**) drivers. Neither manipulation resulted in a significant reduction in Fas2 immunofluorescence intensity ($\Delta F/F$) within the AB-R compartment compared to the empty-GAL4 control (**a**). Data are presented as a dot plot with the median indicated (**d**). Statistical analysis revealed a modest overall effect (Kruskal–Wallis test, $P = 0.0415$), but post hoc comparisons were not significant (R72A10-GAL4 vs. control, $P = 0.2610$; per-GAL4 vs. control, $P = 0.6399$; Dunn’s multiple comparisons test).

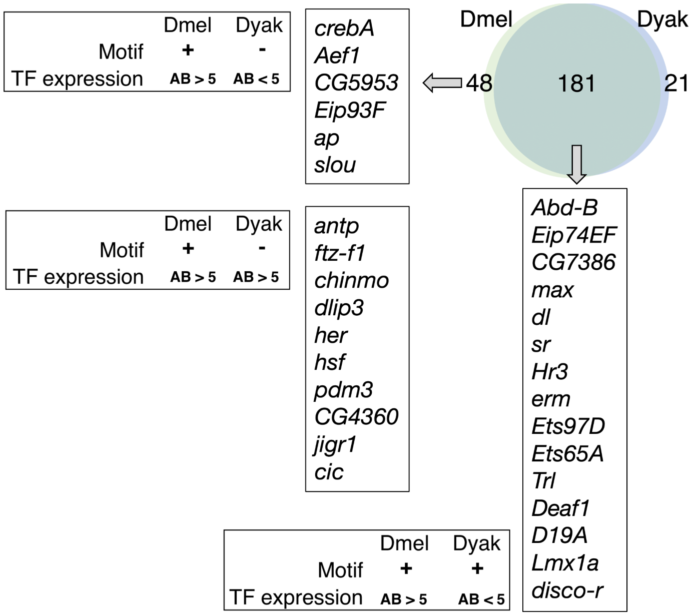


**Supplementary Fig. 16. Selection of candidate transcription factors for single-knockdown analysis of Fas2 regulation in D. melanogaster.** Candidate TFs were prioritized by integrating motif occurrences in *D. melanogaster* and *D. yakuba R11F10* with TF expression levels in $SA^{uni}$ neurons from RNA-seq data. The Venn diagram shows the number of predicted motifs unique to *D. melanogaster* (48), shared between the two species (181), or unique to *D. yakuba* (21). Candidate TFs were grouped according to motif presence (+) or absence (-) in the two species and whether their expression exceeded the cutoff in $SA^{uni}$ neurons ($SA^{uni}$ neurons > 5 or $SA^{uni}$ neurons < 5). Boxes list the TFs selected under each criterion. *Drosophila* species abbreviation used in this figure: Dmel: *D. melanogaster*, Dyak: *D. yakuba*.

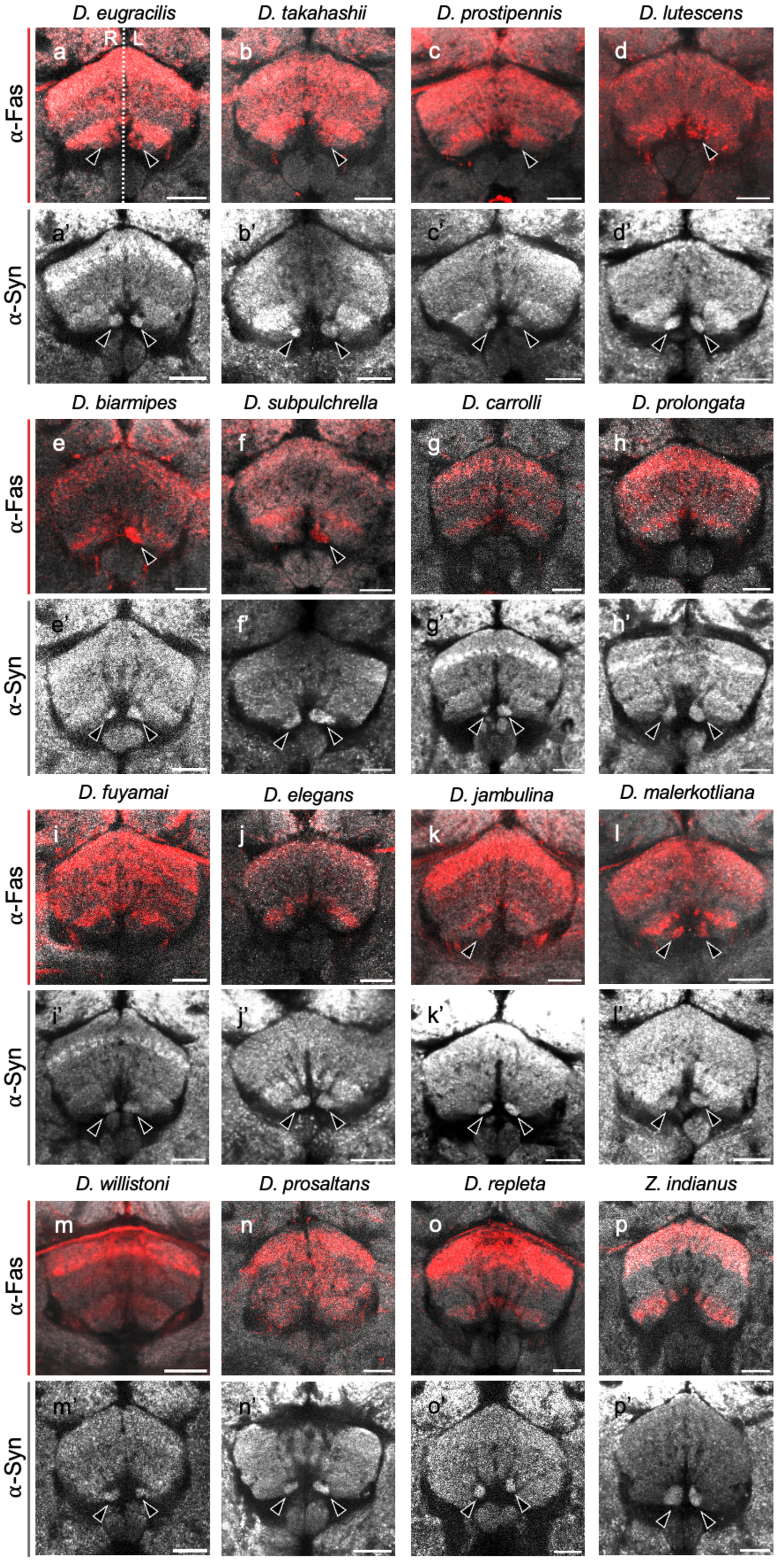


**Supplementary Fig. 17. Morphological analysis of the AB across 16 *Drosophila* species.** Comparative analysis of the AB in 16 *Drosophila* species spanning five phylogenetic groups and

12 subgroups, visualized by immunofluorescence labeling of the synaptic proteins Fasciclin 2 (red, Fas2) and Synapsin (gray, Syn). All brains are oriented as shown in (a). Arrows indicate the AB-R and AB-L compartments. Scale bar: 20 μm.

### Supplemental Dataset Legends

**Dataset S1. Species-level AB lateralization and *D. melanogaster* $SA^{uni}$ neuron transcriptomic, cis-regulatory, chromatin-contact, and phenotype-enrichment analyses.** **Sheet A:** *melanogaster* subgroup species ΔAB/FB among species complexes. **Sheet B:** *D. melanogaster* 1,844 neuron–biased genes in $SA^{uni}$ neurons. **Sheet C:** *D. melanogaster* 650 predicted $SA^{uni}$-specific cis-regulatory elements (CREs). **Sheet D:** *D. melanogaster* 926 $SA^{uni}$-biased genes to at least one $SA^{uni}$-specific CRE through $SA^{uni}$-enriched contacts. **Sheet E:** *D. melanogaster* phenotype enrichment analysis of the same 926 gene set in (sheet D) using ModPhEA.

**Dataset S2. *D. yakuba* $SA^{uni}$-neuron transcriptomic, cis-regulatory profiles and cross-species comparison of $SA^{uni}$-biased transcription factors.** **Sheet A:** *D. yakuba* 1,343 neuron–biased genes in $SA^{uni}$ neurons. **Sheet B:** *D. yakuba* 830 predicted $SA^{uni}$-specific CREs. **Sheet C:** Comparison of $SA^{uni}$-biased genes encoding TFs between *D. melanogaster* and *D. yakuba*.

**Dataset S3. RNAi-based functional analyses of *grain* and *Lim1* in *D. melanogaster* $SA^{uni}$ neurons and genomic information for shared $SA^{uni}$-specific cis-regulatory elements.** **Sheet A:** “Bilateral connectivity” phenotype in $SA^{uni}$ neurons following RNAi-mediated knockdown of *grain* and *Lim1* via *R72A10-GAL4* in *D. melanogaster*. **Sheet B-C:** Quantified Fas2 immunofluorescence intensity ($\Delta F/F0$) within the AB-R compartment following RNAi-mediated knockdown of *grain* and *Lim1* via *R72A10-GAL4* in *D. melanogaster*. **Sheet D:** Genomic information for the 65 CREs shared between *D. melanogaster* and *D. yakuba*.

**Dataset S4. Identification, functional validation, and evolutionary comparison of Fas2 regulatory elements and candidate upstream transcription factors in *D. melanogaster* $SA^{uni}$ neurons.** **Sheet A:** 9 $SA^{uni}$-specific *Fas2* regulatory elements and 14 regulatory elements associated with *Fas2* expression in the remainder of the brain (mainly MB and EB regions). **Sheet B:** Quantified Fas2 immunofluorescence intensity ($\Delta F/F0$) within AB-R compartment, EB and MB in $fas2^{\Delta R11F10}$ mutant flies**.** **Sheet C:** Quantified Fas2 immunofluorescence intensity ($\Delta F/F0$) within

AB-R compartment following RNAi-mediated knockdown of *Trl* via *R72A10-GAL4* in *D. melanogaster*. **Sheet D:** Comparative analysis of conservation and turnover among *D. melanogaster* $SA^{uni}$ neurons within candidate *Fas2* enhancers and their orthologous sequences in *D. yakuba*, together with RPKM expression values of corresponding candidate binding TFs. **Sheet E:** Quantified Fas2 immunofluorescence intensity ($\Delta F/F0$) within AB-R compartment following RNAi-mediated knockdown of 6 candidate TFs via *R72A10-GAL4* in *D. melanogaster*.

**Dataset S5. Activity bout duration, activity bout number, and interbout interval estimates for feeding behavior in *R72A10>fas2-RNAi D. melanogaster* flies.**

**Dataset S6. $\Delta$AB/FB measurements across representative *Drosophila* species and species complexes.**

**Dataset S7. List of wild-type stocks and resources used in this paper.**

**Dataset S8. List of transgenic stocks, experiments and softwares used in this paper.**
